# Sensory neuron remodeling by endocrine signals drives detection and avoidance of toxins from bacterial pathogens

**DOI:** 10.64898/2026.11.30.770383

**Authors:** Likui Feng, Marina K. Smiley, Jinghong J. Tang, Sara Omer, Lars E. P. Dietrich, Javier Marquina-Solis, Cornelia I. Bargmann

**Affiliations:** Lulu and Anthony Wang Laboratory of Neural Circuits and Behavior, The Rockefeller University, New York, NY 10065, USA; Department of Biological Sciences, Columbia University, New York, NY, 10027, USA

**Keywords:** pathogen avoidance, *C. elegans*, pyocyanin, chemosensation, peroxiredoxin, TGF-β, insulin

## Abstract

Sensory preferences can be modified by an animal’s physiological state, but how specific are these changes? We show here that physiological cues can alter behavior through experience-dependent, context-specific remodeling of sensory neuron properties. We find that *C. elegans* avoids the opportunistic pathogen *Pseudomonas aeruginosa* in part by detecting the toxic metabolite pyocyanin. Naïve animals are not strongly repelled by pyocyanin, but exposure to *P. aeruginosa* sensitizes avoidance through a neural pathway that requires AWC^ON^ sensory neurons. Following pathogen exposure, AWC^ON^ neurons exhibit rapid, robust calcium increases to physiological pyocyanin concentrations. These calcium increases, which are characteristic of repellents, are mediated by sensory cGMP signaling and the redox-sensing peroxiredoxin PRDX-2. AWC^ON^ sensitization to pyocyanin results from an endocrine signaling relay: pathogen exposure induces insulin release from the intestine, which in turn recruits neurons that secrete the pathogen-stimulated cytokine *daf-7/*TGF-β. The TGF-β receptor acts in AWC to induce pyocyanin sensitivity, enabling adaptive behavioral avoidance and host defense.

## Introduction

Animals use a variety of behaviors to avoid biological threats from pathogenic microbes, toxic substances, and parasites.^1–6^ Their avoidance strategies typically combine neuronal detection of a potential threat with internal detection of physiological disruption, which can be mediated by cytokines,^1,7^ the noradrenergic system,^2,8^ serotonergic signaling,^9,10^ or neuropeptide signaling.^11^ In one common example, animals that experience intestinal distress after exposure to a novel flavor reject that flavor in the future, a form of associative learning called conditioned taste aversion.^12,13^ In conditioned taste aversion in mice, flies, and worms, sickness-associated internal cues remodel central nervous system circuits to alter behavioral preferences.^9,13–15^ Here we show that peripheral sensory neurons can also be remodeled by context-specific cues to promote pathogen avoidance behavior.

*Pseudomonas aeruginosa,* an opportunistic pathogen of humans, animals, and plants, is common in the natural habitat of the nematode *Caenorhabditis elegans*, and interactions between these two species have been widely used to study *C. elegans* immune responses and behavioral defenses.^1,9,11,16–19^ For example, *P. aeruginosa* exposure elicits conditioned aversion to specific pathogen odors through experience-dependent neural circuit changes,^9^ alters social behaviors by inducing pheromone receptor gene expression,^20^ and drives transgenerationally-inherited changes in odor preference via small RNAs.^7^ In addition, *C. elegans* is initially attracted to a lawn of pathogen, but alters its foraging preferences to avoid the lawn after a few hours of exposure. Lawn avoidance behaviors are also induced by other toxic bacteria or chemical toxins, but not by non-pathogenic *Pseudomonas* strains,^10,21–24^ suggesting that *C. elegans* distinguishes harmful bacteria from bacterial food. Species-specific bacterial signals for lawn avoidance include the *P. aeruginosa* metabolites pyochelin and phenazine-1-carboxamide,^1,25^ which are sensed by ASJ sensory neurons, and the *Serratia marcescens* metabolite Serrawettin, which is sensed by AWB sensory neurons.^26^

*C. elegans* avoidance of *P. aeruginosa* lawns is stimulated by the TGF-β-related cytokine DAF-7 and FLP-1 neuropeptides, and inhibited by oxygen-sensing neurons, tyramine/octopamine neurotransmitters, and the insulin-like peptide INS-11.^1,11,27,28^ Avoidance of other bacterial pathogens requires partly overlapping genes.^26,29,30^ Lawn avoidance and other pathogen-related behaviors engage a significant fraction of the 302 neurons in the compact *C. elegans* nervous system, suggesting that these behaviors are highly tuned and relevant to the animal’s survival.

Here, we show that chemosensory neurons are selectively remodeled by internal cues to enable pathogen-specific lawn avoidance behaviors. Starting from a *Pseudomonas aeruginosa* genetic screen, we identify the bacterial toxin pyocyanin as a dominant aversive cue in the lawn avoidance assay. Pyocyanin avoidance relies upon the *C. elegans* AWC^ON^ chemosensory neurons and the redox-active peroxiredoxin PRDX-2 in AWC, but these sensory neurons are only activated by pyocyanin after the pathogen triggers an endocrine relay involving insulin signaling and subsequent TGF-β cytokine signaling. The endocrine signals remodel AWC^ON^ to confer acute pyocyanin sensitivity and a context-dependent behavioral response.

## Results

### Pathogen-derived pyocyanin promotes host pathogen avoidance behavior

To identify signals driving pathogen avoidance, we screened mutants of *Pseudomonas aeruginosa* PA14 (henceforth, PA14) for their effect on *C. elegans* behaviors (Figures 1A and S1A). Lawn avoidance was significantly reduced on eight PA14 strains, including *Δphz* (Figures 1B-1C and S1A). The *Δphz* strain eliminates two redundant operons, *phz1* (*phzA1–G1*) and *phz2* (*phzA2–G2*),^31^ which encode enzymes required for biosynthesis of the phenazine precursor phenazine-1-carboxylic acid (PCA) and downstream metabolites (Figure 1B). Among the other strains that affected lawn avoidance, *ΔgacA*, *ΔlasR*, *ΔpsrA*, *ΔrhlR,* and *ΔpqsR* are regulators of quorum sensing and virulence that also affect phenazine biosynthesis.^31–33^

**Figure 1.**
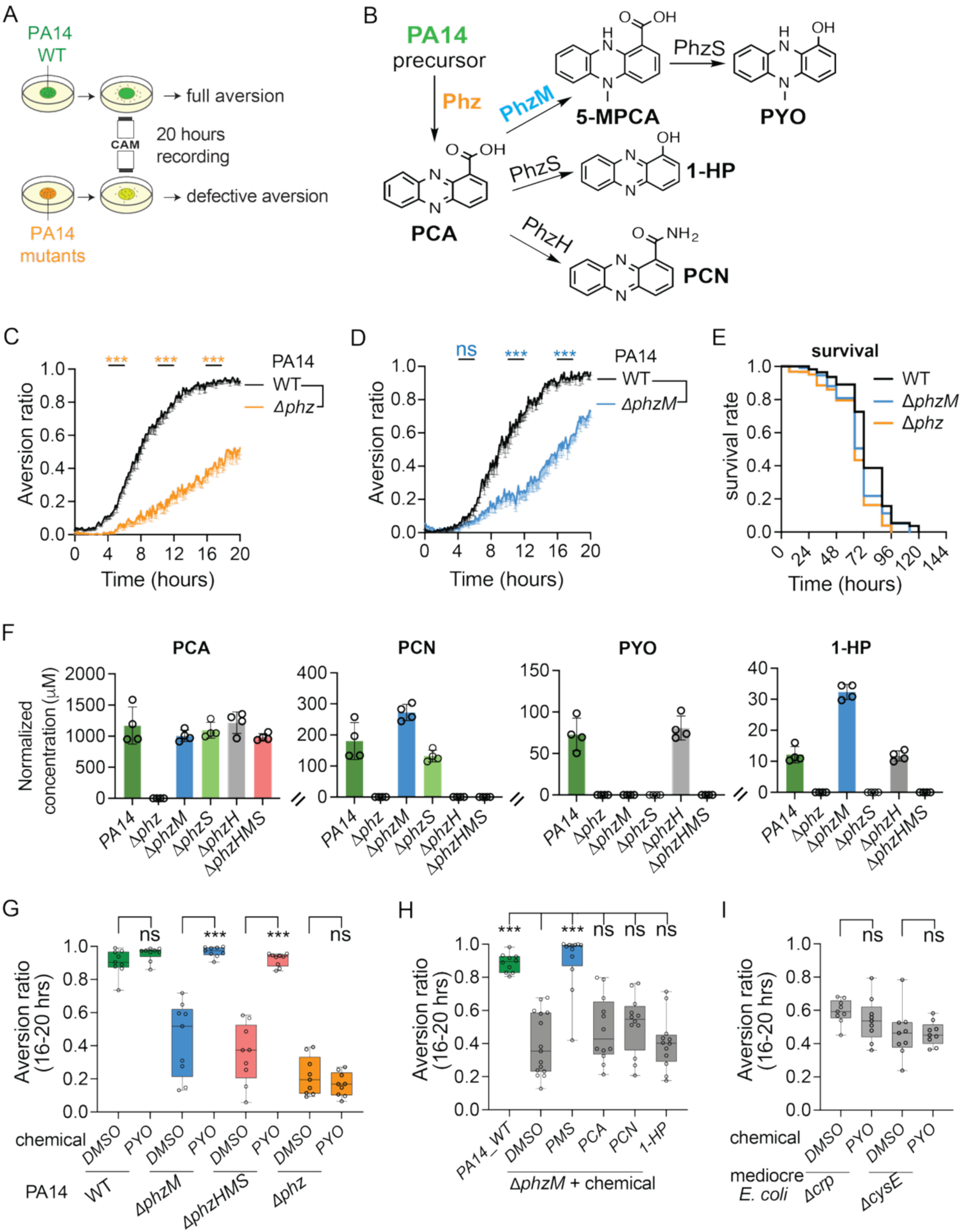
Methylated phenazines from *Pseudomonas aeruginosa* PA14 promote *C. elegans* lawn avoidance behavior. (A) Behavioral screen. Animals are recorded on a small bacterial lawn for 20 hours (∼15 animals/assay). The aversion ratio is the fraction of animals off the lawn at each time point. A 20-hour long PA14 lawn avoidance is shown in Supplemental Video 1 (2400x speed). (B) Phenazine biosynthesis pathways in PA14. **PCA**, phenazine-1-carboxylic acid. **PYO**, pyocyanin. **PCN**, phenazine-1-carboxamide. **1-HP**, 1-hydroxyphenazine. **5-MPCA**, 5-methyl-PCA. (C) Δ*phz* mutant bacterial lawns are less aversive to *C. elegans* than PA14 lawns (PA14, n=33; Δ*phz* mutant, n=11). (D) Δ*phzM* mutant bacterial lawns are less aversive to *C. elegans* than PA14 lawns (PA14, n=13; Δ*phzM* mutant, n=12). For C and D, behavioral traces are shown as mean of all replicates (n), with SEM and quantification performed by comparing average aversion ratios at 4-6 hours, 10-12 hours and 16-18 hours. ns, not significant, ***P<0.001 by two-tailed unpaired t test. (E) Survival of wild-type animals on PA14 and phenazine biosynthesis mutants at 25°C. (F) Quantitative determination of PCA, PCN, PYO (pyocyanin), and 1-HP from PA14 and in phenazine biosynthesis mutants (normalized in 100 μL volume). (G) Behavioral rescue of lawn avoidance by pyocyanin (PYO, 5 μg) supplementation of phenazine biosynthesis mutants. PMS is a methylated phenazine related to 5-MPCA. (H) Behavioral rescue of Δ*phzM* lawn avoidance by different phenazines (5 μg each). (I) Pyocyanin (PYO) supplementation of the *E. coli* mutants *Δcrp* and *ΔcysE*, which induce lawn avoidance at similar levels to Δ*phzM*.^10^ For G-I, each data point represents the average aversion ratio across 16-20 hours in a single assay (n=9-15 across conditions). Results are shown with median ± quartiles in boxes and Min to Max whiskers. ns, not significant, ***P<0.001 by two-tailed, unpaired t test (G, I) or one-way ANOVA corrected by Dunnett’s multiple comparisons test (H).

Phenazines are heterocyclic compounds that enhance *Pseudomonas* virulence in humans, fungi, and *C. elegans* by disrupting redox homeostasis, iron uptake, and mitochondrial function.^34–39^ To narrow down compounds that induce aversion, we examined lawn avoidance in the phenazine biosynthetic mutants *ΔphzM*, *ΔphzS*, and *ΔphzH,* as well as double and triple mutants. These experiments implicated the methylated phenazines pyocyanin (PYO) and 5-methyl-PCA (5-MPCA), which are produced by the methyltransferase PhzM, as drivers of pathogen avoidance. A Δ*phzM* mutant strain lacking methylated phenazines was significantly less aversive than PA14, although more aversive than the Δ*phz* strain that lacks all phenazines (Figures 1B-1D). By contrast, the Δ*phzH* strain that lacks phenazine-1-carboxamide (PCN) and the Δ*phzS* strain that lacks 1-hydroxyphenazine (1-HP) remained highly aversive (Figure S1B). The Δ*phzHMS* triple mutant strain resembled Δ*phzM,* without showing additive defects (Figure S1B). Thus methylated phenazines such as pyocyanin are required for robust lawn avoidance, but other PA14 signals can elicit moderate avoidance behaviors.

Both Δ*phz* and Δ*phzM* mutants killed wild-type *C. elegans* as efficiently as wild-type PA14 in the assay conditions (slow killing) (Figure 1E), indicating that reduced pathogenesis is not the primary reason for their reduced effect on behavior. However, a PA14 strain with elevated methylated phenazines due to increased *phzM* copy number (BigBlue),^40,41^ killed animals more quickly than wild-type PA14 did (Figure S1C), confirming that methylated phenazines are toxic to *C. elegans*.^39^

To validate the involvement of *phz*-dependent methylated phenazines, we profiled the phenazine content and biological activity of PA14 strains under the growth conditions used in the behavioral assay (Figure S1D). PCA was the most abundant phenazine, PCN and pyocyanin were present at intermediate levels, and 1-HP was the least abundant (Figure 1F); 5-MPCA, which is a chemically reactive and hydrophilic intermediate, was not detected for technical reasons. As expected, Δ*phzM* mutants lacked pyocyanin but had elevated levels of PCN and 1-HP, while Δ*phzHMS* mutants only produced PCA.

Adding physiological levels of pyocyanin to Δ*phzM* or Δ*phzHMS* fully restored *C. elegans* lawn avoidance behavior, confirming the significance of this methylated phenazine (Figure 1G). A second methylated phenazine (the 5-MPCA analog PMS)^32,42^ also restored lawn avoidance on Δ*phzM*, but physiological levels of PCA, PCN, or 1-HP did not restore avoidance, matching the effects of the biosynthetic mutants (Figure 1H). Adding pyocyanin to PA14 *Δphz* or to aversive *E. coli* mutant strains did not increase their moderate lawn avoidance (Figures 1G and 1I), indicating that other phenazines are necessary for pyocyanin sensitivity. In summary, pyocyanin is necessary but not sufficient for robust lawn avoidance.

### The chemosensory AWC neurons promote lawn avoidance

*C. elegans* senses its external environment using well-characterized chemosensory neurons.^43^ To ask how pyocyanin is detected, we examined PA14 lawn avoidance in *C. elegans* mutants defective in chemosensation. The cGMP-gated channels encoded by *tax-2* and *tax-4* and the TRPV channels encoded by *osm-9* and *ocr-2* act in different groups of chemosensory neurons (Figure S2A). *tax-4* and *tax-2* mutants were highly defective in PA14 lawn avoidance, but *ocr-2* and *osm-9* mutants were not (Figures 2A and S2B). Transgenic rescue of *tax-4* in either AWC or BAG chemosensory neurons, but not in eight other classes of chemosensory neurons, partially restored avoidance behavior (Figure 2B). The AWC neurons detect attractive odors including isoamyl alcohol (IAA) and 2-butanone,^44^ while BAG neurons sense oxygen and carbon dioxide, whose levels are affected by bacterial lawns.^45,46^

**Figure 2.**
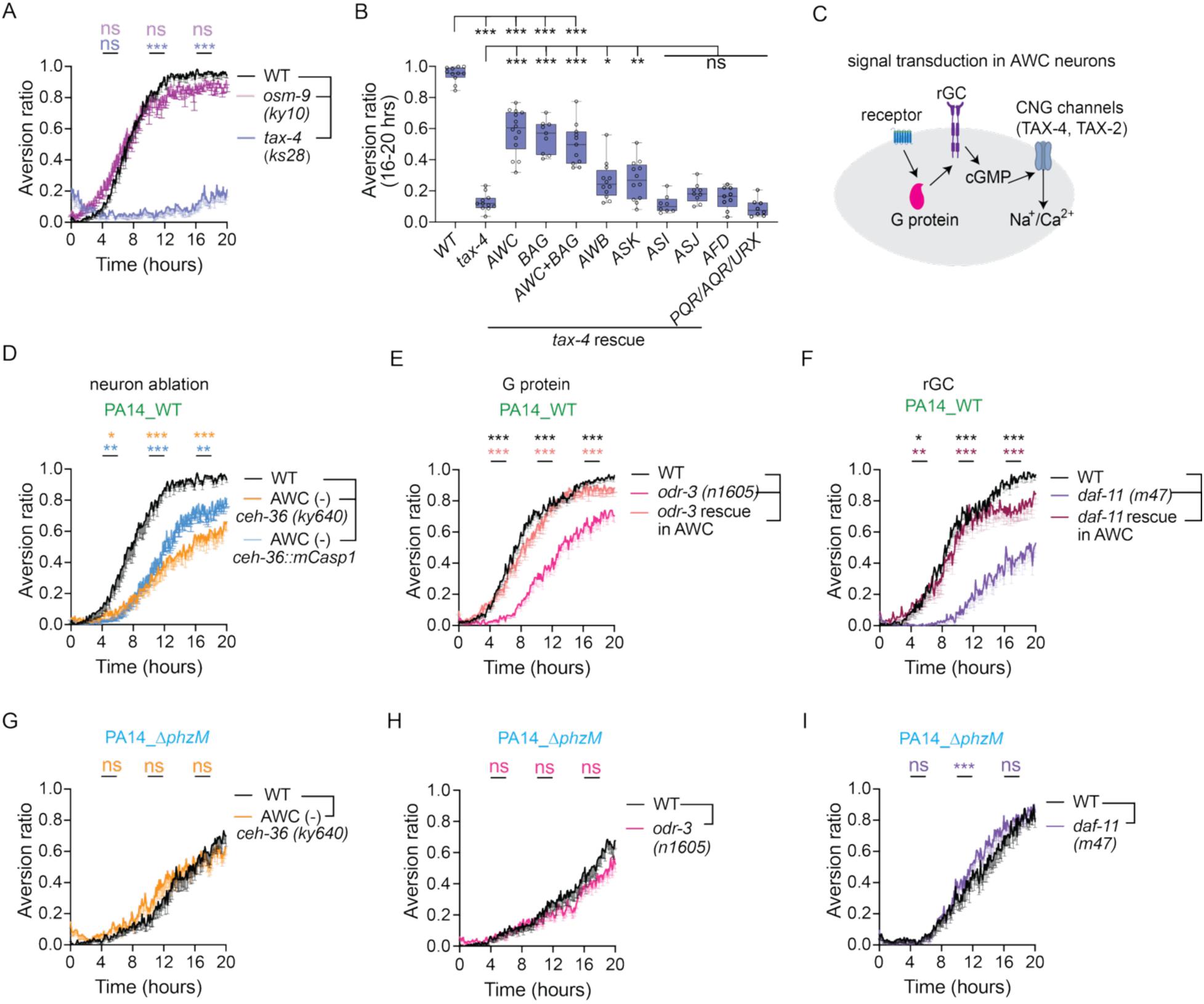
*C. elegans* AWC chemosensory neurons promote pathogen avoidance. (A) Lawn avoidance responses of *C. elegans tax-4* and *osm-9* mutants, which have defective chemosensory signal transduction (n=9-14 across genotypes). Related to Figure S2B. (B) Neuron-specific transgenic rescue of the cyclic nucleotide-gated channel mutant *tax-4*. Each data point represents the average aversion ratio across 16-20 hours in a single assay (n=8-14 across genotypes). Results are shown with median ± quartiles in boxes and Min to Max whiskers. ns, not significant, *P<0.05, **P<0.01, ***P<0.001 by one-way ANOVA corrected by Tukey’s multiple comparisons test. (C) Signal transduction in AWC neurons. G protein-coupled receptors regulate heterotrimeric G proteins including ODR-3 (Gi), which regulate levels of cyclic GMP (cGMP) synthesized by receptor-like guanylate cyclases including DAF-11(rGC), which regulates TAX-4/TAX-2 cGMP-gated channels. (D) Inactivation of AWC neurons by caspase expression (mCasp1) or the AWC cell fate mutant *ceh-36* results in reduced PA14 lawn avoidance (n=11-12). Related to Figure S2C. (E) A defect in PA14 lawn avoidance in *odr-3* mutants is rescued by *odr-3* expression in AWC neurons (n=14-16). (F) A defect in PA14 lawn avoidance in *daf-11* mutants is rescued by *daf-11* expression in AWC neurons (n=9 in each genotype). (G-I) Comparable avoidance of Δ*phzM* lawns in wild-type *C. elegans* (n=9-14), the AWC cell fate mutant *ceh-36* (G, n=9), the G protein mutant *odr-3* (H, n=14), and the receptor guanylate cyclase mutant *daf-11* (I, n=9). For A and D-F, ns, not significant, *P<0.05, **P<0.01, ***P<0.001 by one-way ANOVA corrected by Dunnett’s multiple comparisons test. For G-I, ns, not significant, ***P<0.001 by two-tailed unpaired t test.

We next examined strains in which individual chemosensory neurons were ablated by caspase expression. AWC neurons were required for full PA14 lawn avoidance, but BAG neurons and several other chemosensory neurons were not (Figures 2D and S2C). In agreement with this result, lawn avoidance was defective in an AWC cell fate mutant, *ceh-36* (Figure 2D). These results implicate AWC neurons in pathogen avoidance, although other sensory neurons also contribute (see below).^47^

Animals lacking the ODR-3, a G-alpha protein required for AWC responses to most odors (Figure 2C),^48^ showed significant PA14 lawn avoidance defects (Figures 2E and S2D). Transgenic rescue of *odr-3* in AWC neurons restored lawn avoidance behavior (Figure 2E). No defects were observed in mutants affecting 57 G-protein-coupled receptor (GPCR) genes expressed in AWC,^49^ although these results should be considered preliminary since only one allele of each gene was examined (Figure S2E). AWC signal transduction relies upon cGMP-producing receptor guanylate cyclases; among those expressed in AWC, PA14 lawn avoidance defects were observed in two alleles of *daf-11* (Figures 2F and S2F-S2G). Transgenic rescue of *daf-11* in AWC neurons restored lawn avoidance behavior (Figure 2F). *gcy-12* guanylate cyclase mutants and one of two tested *gcy-19* alleles had mild lawn avoidance defects (Figures S2G and S2H), whereas *odr-1* mutants that are defective in most AWC odor responses had normal lawn avoidance (Figure S2I).^25,43,48–52^ These results indicate that the cGMP signaling pathway involving ODR-3, DAF-11, and TAX-4 acts in AWC to promote pathogen avoidance.

To assess the relationship between AWC neurons and pyocyanin avoidance, we tested AWC-deficient *C. elegans* mutants on PA14 mutant strains. In contrast with their reduced avoidance of wild-type PA14, AWC-deficient mutants resembled wild-type animals when tested on pyocyanin-deficient strains (Figures 2G and S2J), as did *odr-3* and *daf-11* mutants (Figures 2H and 2I). These results suggest that AWC signaling is specifically required for the pyocyanin-dependent component of lawn avoidance.

### Pathogen exposure sensitizes AWC^ON^ neuronal responses to pyocyanin

The asymmetric AWC^ON^ and AWC^OFF^ neurons respond to overlapping sets of attractive odors with transient decreases in AWC calcium levels.^44,53–55^ We examined responses to purified phenazines in animals expressing GCaMP calcium indicators in AWC^ON^ and AWC^OFF^ neurons and found that 200 µM pyocyanin rapidly increased AWC^ON^ calcium levels in animals that had been exposed to PA14 for 14-16 hours, but did not affect AWC^ON^ calcium levels in naïve animals (Figures 3A-3B and S3A-S3B). After pyocyanin removal, AWC^ON^ calcium returned to baseline levels. The phenazines PCA, PCN, and 1-HP did not affect AWC^ON^ activity either before or after exposure to PA14 (Figures S3C and S3D); these phenazines were also not essential for lawn avoidance (Figure 1). These observations suggest that sustained exposure to PA14 sensitizes AWC^ON^ neurons to pyocyanin.

**Figure 3.**
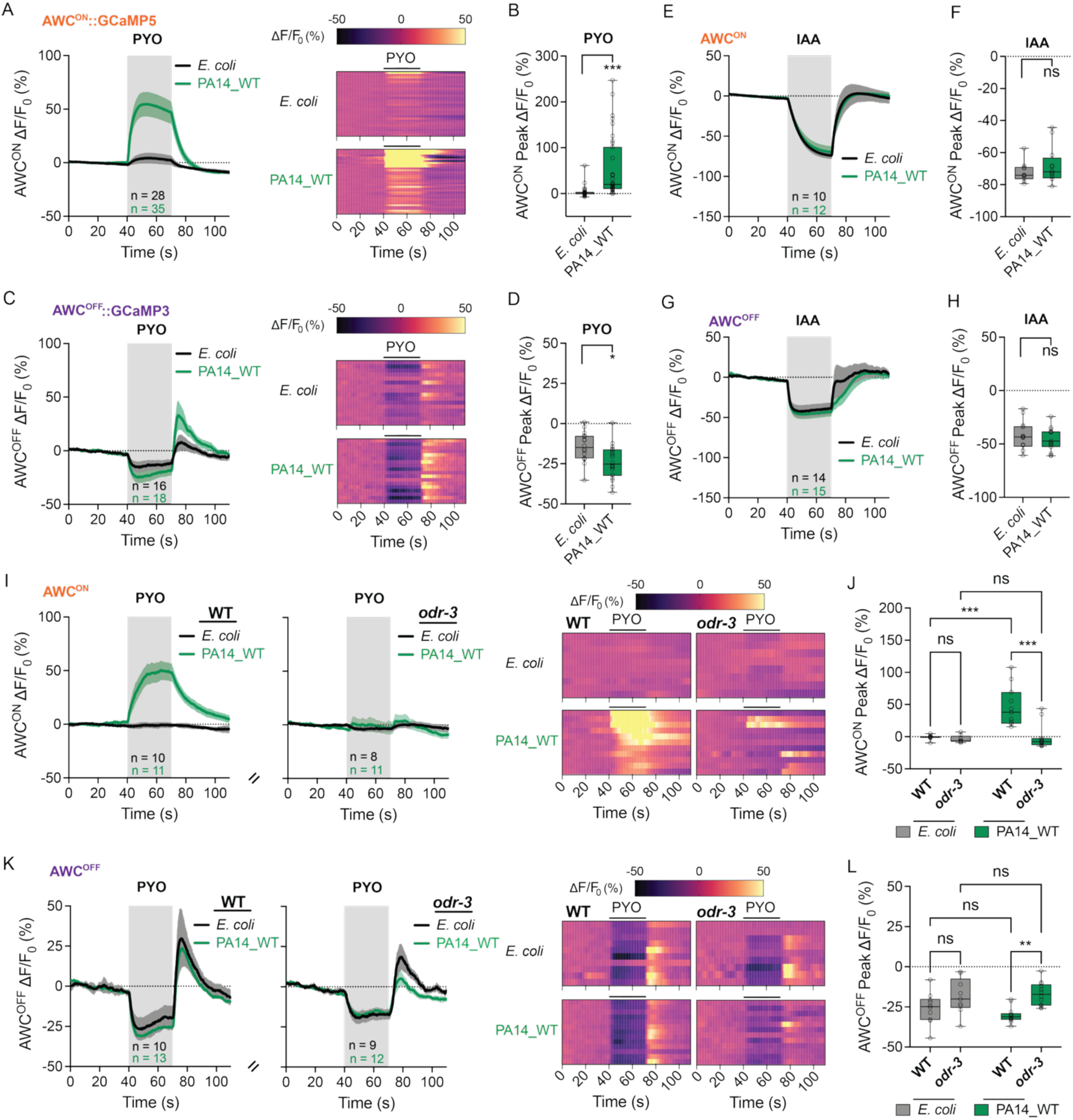
Pathogen exposure sensitizes AWC neuronal responses to pyocyanin. (A) AWC^ON^ calcium responses to pyocyanin (200 µM) in animals exposed to PA14 for 14-16 hours. Pyocyanin did not elicit a calcium increase in animals grown on *E. coli*. Left panel, average responses; right panel, heat map of all responses. (B) Quantification of peak changes in fluorescence intensity from (A). (C) AWC^OFF^ calcium was reduced by pyocyanin (200 µM) in animals exposed to PA14 for 14-16 and in animals grown on *E. coli*. Left panel, average responses; right panel, heat map of all responses. (D) Quantification of peak changes in fluorescence intensity from (C). (E) AWC^ON^ calcium was reduced by isoamyl alcohol (IAA, 10^5 dilution, ∼ 92 µM) regardless of food experience. (F) Quantification of peak changes in fluorescence intensity from (E). (G) AWC^OFF^ calcium was reduced by isoamyl alcohol (IAA, 10^5 dilution, ∼ 92 µM) regardless of food experience. (H) Quantification of peak changes in fluorescence intensity from (G). (I) AWC^ON^ calcium responses to pyocyanin (200 µM) were absent in *odr-3* mutants exposed to PA14 or *E. coli* for 14-16 hours. Wild-type animals were tested in parallel. Left panels, average responses; right panels, heat map of all responses. (J) Quantification of peak changes in fluorescence intensity from (I). (K) AWC^OFF^ calcium was reduced by pyocyanin (200 µM) in *odr-3* mutants regardless of food experience. Wild-type animals were tested in parallel. Left panels, average responses; right panels, heat map of all responses. (L) Quantification of peak changes in fluorescence intensity from (K). For GCaMP traces (A, C, E, G, I, K), light grey shading indicates the 30 s stimulus pulse, lines represent mean response, shaded area indicates SEM, and n=number of animals tested. In heatmaps (A, C, I, K) each row indicates the response from an individual animal. In bar graphs (B, D, F, H, J, L), each data point represents an individual animal, and figures show median, first and third quantile, and Min to Max whiskers. ns, not significant, *P<0.05, **P<0.01, ***P<0.001. P values were derived from two-tailed Mann-Whitney test (B, D, F, H), and two-way ANOVA with Tukey’s multiple comparisons test (J, L).

Calcium levels in AWC^OFF^ neurons decreased in response to pyocyanin regardless of prior PA14 exposure, followed by a calcium increase after pyocyanin removal (Figures 3C and 3D). This activity pattern resembled the typical AWC response to attractive odors. PCA or PCN also decreased AWC^OFF^ calcium regardless of prior PA14 exposure (Figures S3E and S3F). Calcium levels in both AWC^ON^ and AWC^OFF^ decreased in response to the attractive odor isoamyl alcohol regardless of PA14 exposure (Figures 3E-3H), and 2-butanone-induced decreases in AWC^ON^ calcium were unaffected by PA14 (Figures S3G and S3H).

AWC^ON^ responses to pyocyanin were eliminated in *odr-3* G protein mutants (Figures 3I and 3J), matching the requirement for *odr-3* in lawn avoidance; AWC^OFF^ responses in *odr-3* were modestly diminished (Figures 3K and 3L). AWC neurons in *daf-11* guanylate cyclase mutants did not respond to pyocyanin (Figure S3I).

Taken together, these calcium imaging results align the properties of AWC^ON^ with pathogen aversion behavior. They suggest that pyocyanin can act as a repellent by activating AWC^ON^, but only after the neuron is sensitized by PA14 exposure. Other phenazines that do not elicit lawn aversion do not activate AWC^ON^, and several phenazines inhibit AWC^OFF^, including those that do and do not elicit aversion.

### The peroxiredoxin PRDX-2 is required for pathogen avoidance and pyocyanin detection

Sensory responses in AWC are initiated by odor-specific receptors upstream of the guanylate cyclase/cGMP pathway. Since the screen of AWC-expressed G protein-coupled receptors did not yield candidates, we sought other molecules that might allow AWC^ON^ to detect pyocyanin during lawn avoidance. In humans, the aryl hydrocarbon receptor (AhR) detects pyocyanin and other phenazines to regulate transcription,^56^ but the *C. elegans* AhR homolog AHR-1 was not required for lawn avoidance (Figure S4A), nor was the *C. elegans* nuclear hormone receptor NHR-86, which binds the phenazine PCN to trigger gene expression changes and intestinal immunity,^19^ (Figure S4B). An indirect mechanism for pyocyanin sensing could result from its ability to generate reactive oxygen species (ROS) via light-sensitive mechanisms.^22,57^ Indeed, ROS generated by pyocyanin and other compounds can activate the *C. elegans* light-activated transmembrane receptor LITE-1 and the peroxiredoxin PRDX-2 to drive behavioral avoidance.^22,58^ Light-dependent avoidance requires pyocyanin concentrations 10 to 100-fold higher than those on PA14 lawns,^22,23^ but these observations inspired further examination of this signaling pathway.

*prdx-2* mutants had strong behavioral defects in pathogen avoidance resembling those of AWC-deficient strains (Figure 4A). *prdx-2* is expressed in the AWC^ON^ neuron and in other neurons,^49^ and transgenic expression of *prdx-2* in AWC^ON^ restored pathogen avoidance (Figures 4B and S4C-S4E). By contrast, pathogen avoidance was normal in animals lacking the light-activated receptor LITE-1 and its paralog GUR-3 (Figure 4A), and expression of *prdx-2* in the I2 neurons implicated in light responses did not rescue pathogen avoidance (Figure 4B), demonstrating that pathogen avoidance is distinct from the light response.

**Figure 4.**
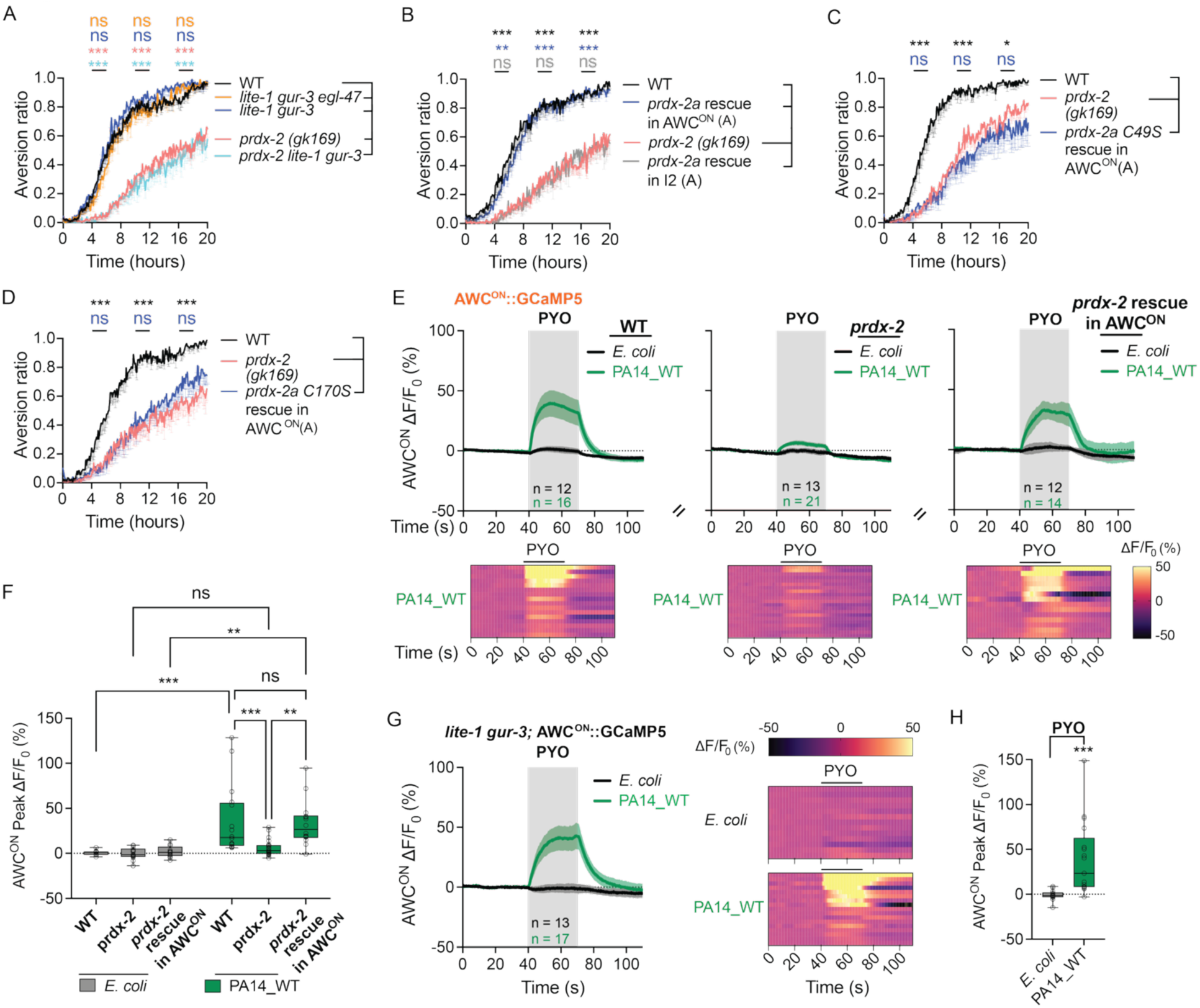
The peroxiredoxin PRDX-2 acts in AWC neurons to promotes pathogen avoidance and pyocyanin responses. (A) PA14 lawn avoidance is defective in *prdx-2* mutants, with no effect of *lite-1 or gur-3* genes implicated in light or hydrogen peroxide avoidance (WT, n=12; n=9 for all mutants). (B) Expression of a *prdx-2a* cDNA in the AWC^ON^ neurons, but not in the light- and hydrogen peroxide-detecting I2 neurons, rescues lawn avoidance (n=9 across genotypes). The structure of the *prdx-2* locus and rescue with other *prdx-2* isoforms are shown in Figure S4. (C) The predicted catalytic mutant *prdx-2a(C49S)* did not rescue *prdx-2* lawn avoidance (n=9 across genotypes). (D) The predicted catalytic mutant *prdx-2a(C170S)* did not rescue *prdx-2* lawn avoidance (n=9 across genotypes). For A-D, traces are shown as means of all replicates and SEM. ns, not significant, *P<0.05, **P<0.01, ***P<0.001 by one-way ANOVA corrected by Dunnett’s multiple comparisons test. (E) AWC^ON^ calcium responses to pyocyanin (200 µM) in wild-type, *prdx-2* mutants, and *prdx-2* mutants rescued in AWC^ON^ neurons, in control conditions (*E. coli)* or after PA14 exposure. Upper panels, average responses; lower panels, heat map of calcium responses in animals exposed to PA14. (F) Quantification of peak changes in fluorescence intensity in (E). (G) Loss of *lite-1* and *gur-3* had no effect in AWC^ON^ responses to pyocyanin (200 µM) after pathogen exposure. Left panel, average responses; right panel, heat map of all responses. (H) Quantification of peak changes in fluorescence intensity from (G). For GCaMP traces (E, G), light grey shading indicates the 30 s stimulus pulse, lines represent mean response, shaded area indicates SEM, and n=number of animals tested. In heatmaps (E, G), each row indicates the response from an individual animal. In bar graphs (F, H), boxes show median, first and third quartile, and whiskers show full range of values. ns, not significant, **P<0.01, ***P<0.001. P values were derived from two-tailed Mann-Whitney test (H) or two-way ANOVA with Tukey’s multiple comparisons test (F).

Peroxiredoxins are antioxidant enzymes that catalyze the reduction of peroxide species primarily through two highly conserved cysteine residues.^59^ Replacing either of these cysteines with serine eliminated the biological activity of *prdx-2,* suggesting a requirement for its catalytic function (Figures 4C and 4D). A *prdx-2* reporter was expressed in AWC^ON^ neurons but not significantly altered by pathogen exposure (Figures S4F-S4G).

PRDX-2 was also required for AWC^ON^ calcium responses to pyocyanin, which were greatly reduced in *prdx-2* mutants and restored by rescuing *prdx-2* in AWC^ON^ neurons (Figures 4E and 4F). AWC^ON^ calcium responses to the attractive odor isoamyl alcohol were intact in *prdx-2* mutants, indicating that *prdx-2* affects only a subset of AWC^ON^ responses (Figures S4H and S4I). AWC^OFF^ responses to pyocyanin were minimally altered by *prdx-2* (Figures S4J and S4K). Thus, both behavioral lawn avoidance and AWC^ON^ pyocyanin responses depend on *prdx-2*.

PRDX-2, LITE-1, and the related receptor GUR-3 act in I2 and other sensory neurons to elicit hydrogen peroxide avoidance.^58,60^ Pyocyanin responses in AWC^ON^ did not require *lite-1* and *gur-3* (Figures 4G and 4H), distinguishing the pyocyanin response from the hydrogen peroxide response.^58,60^ Mutations affecting the enzymes thioredoxin and thioredoxin reductase reduce hydrogen peroxide avoidance,^60^ but have minimal effects on PA14 lawn avoidance, and related enzymes including other peroxiredoxins or their functional partner glutathione reductase also appeared unimportant for lawn avoidance (Figures S5A-S5D). AWC^ON^ calcium levels were not significantly affected by hydrogen peroxide regardless of pathogen exposure (Figures S5E and S5F).

These results indicate that *prdx-2* promotes pyocyanin responses in AWC^ON^ and behavioral and cellular responses to hydrogen peroxide through different mechanisms. Although both require *prdx-2,* pyocyanin responses and pathogen avoidance are mediated by a G-protein regulated cGMP signaling pathway in AWC^ON^, whereas hydrogen peroxide responses are distributed among multiple neurons and dependent on GUR-3 and LITE-1 channels.

### Pathogen induces intestinal insulin secretion to promote PA14 lawn avoidance

AWC^ON^ activation by pyocyanin only occurs after PA14 exposure, suggesting that it depends on a sensitizing signal. Exogenous pyocyanin could not elicit behavioral avoidance in the Δ*phz* strain lacking multiple phenazines (Figure 1G), suggesting that Δ*phz* eliminates the sensitizing signal for pyocyanin avoidance as well as pyocyanin itself.

If that model is correct, *C. elegans* genes that affect sensitization should affect behavioral responses to PA14 but not to the Δ*phz* strain. Therefore, we screened *C. elegans* mutants by comparing their avoidance of PA14 versus Δ*phz*. Animals lacking the insulin-like gene *ins-1* were defective in PA14 lawn avoidance but avoided Δ*phz* lawns as well as wild-type animals, potentially implicating *ins-1* in pyocyanin sensitization (Figure 5A). Additional behavioral tests of *ins-1* mutants across bacterial strains were consistent with this possibility (Figures S6A and S6B). Transgenic rescue of *ins-1* from its endogenous promoter fully restored pathogen avoidance behavior (Figure S6C).

**Figure 5.**
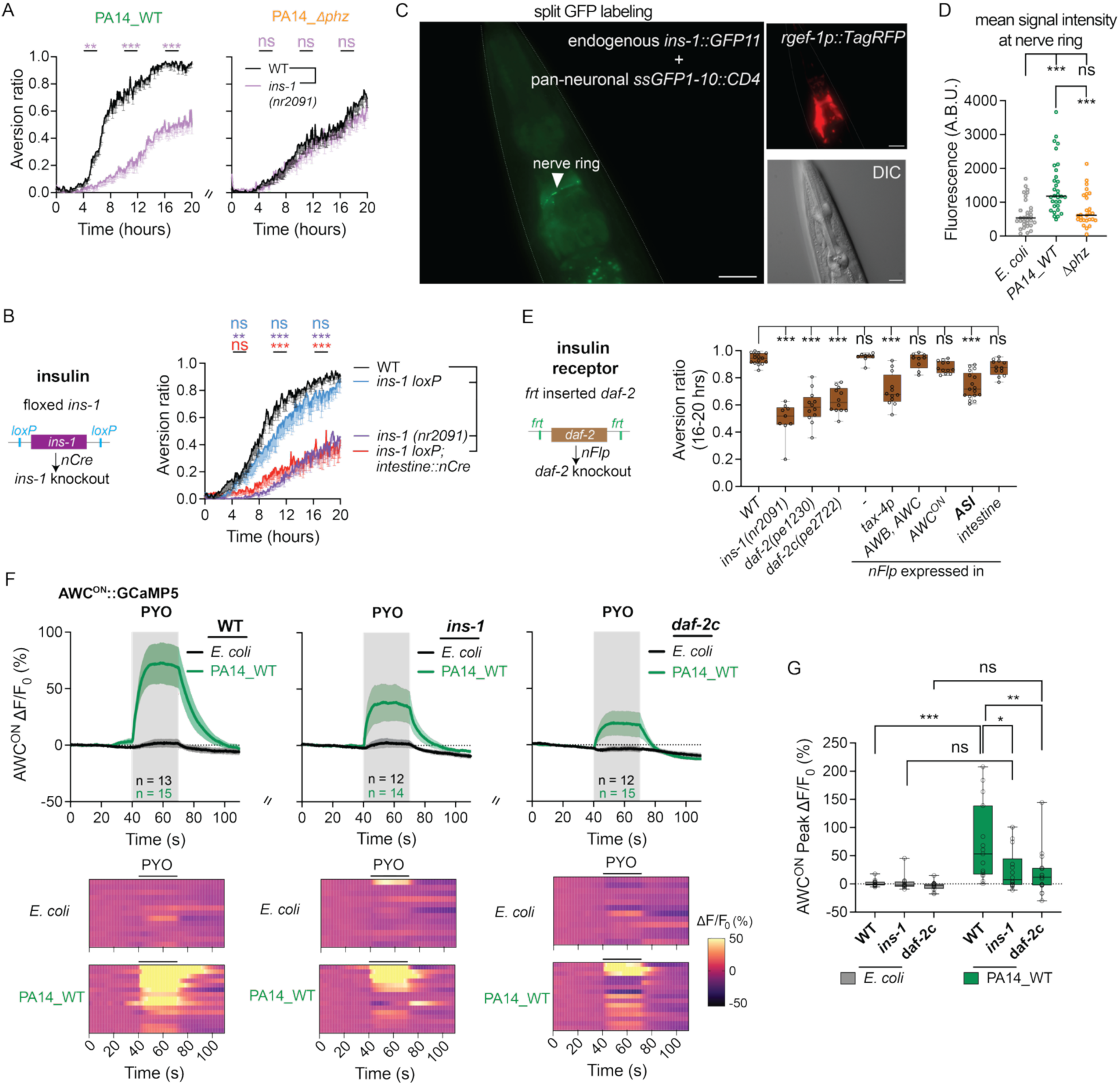
An intestine-derived insulin promotes pathogen avoidance and neuronal pyocyanin responses. (A) *ins-1(nr2091)* mutants were defective in PA14 lawn avoidance, but resembled wild-type in Δ*phz* lawn avoidance (n=9-11 across conditions). A second *ins-1* allele and additional bacterial strains were tested in Figures S6A and S6B. (B) Intestine-specific deletion of *ins-1* resulted in defective PA14 lawn avoidance (n=8-9 across genotypes). Additional cell types were tested for deletion and rescue in Figures S6C and S6D. For A and B, behavioral traces were shown as mean of all replicates and SEM. ns, not significant, **P<0.01, ***P<0.001 by two-tailed unpaired t-test (A) or one-way ANOVA corrected by Dunnett’s multiple comparisons test (B). (C) Representative images of split GFP labeled INS-1 after exposed to *P. aeruginosa* for 12 hours. Animals expressed endogenous *ins-1::GFP11* and pan-neuronal *ssGFP1-10::CD4*.^62^ Arrow indicates GFP signal observed along the nerve ring of animals. TagRFP was used as a pan-neuronal marker. Scale bars are 20 μm. (D) Quantification of mean GFP signal intensity at the nerve ring of animals after exposure to different bacteria. Each dot indicates mean GFP intensity in individual animals. *E. coli*, n=31; PA14, n=32; Δ*phz*, n=27 ns, not significant, ***P<0.001 by one-way ANOVA corrected by Tukey’s multiple comparisons test. (E) *daf-2* mutations or cell-specific deletion of *daf-2* in ASI neurons caused significant defects in PA14 lawn avoidance. Each data point represents the average aversion ratio across 16-20 hours in a single assay (n=8-15 across genotypes). Results are shown with median ± quartiles in boxes and Min to Max whiskers. ns, not significant, ***P<0.001 by one-way ANOVA corrected by Dunnett’s multiple comparisons test. Additional behavioral traces are shown in Figure S6F. (F) AWC^ON^ calcium responses to pyocyanin (200 µM) were reduced in *ins-1* or *daf-2c* mutants after exposed to PA14. Wild-type animals and *E. coli* treatment were tested in parallel. Upper panels, average responses; lower panels, heat map of all responses. In GCaMP traces, light grey shading indicates the 30 s stimulus pulse, lines represent mean response, and shaded area indicates SEM. In heatmaps, each row indicates the response from an individual animal. (G) Quantification of peak changes in fluorescence intensity from (F). In bar graph, each data point represents an individual animal, and figures show median, first and third quantile, and Min to Max whiskers. ns, not significant, *P<0.05, **P<0.01, ***P<0.001. P values were derived from two-way ANOVA with Tukey’s multiple comparisons test.

*ins-1* encodes a secreted insulin-like peptide related to mammalian insulin.^61^ The pattern of lawn avoidance of *ins-1* mutants on PA14 resembles that of AWC-deficient animals. However, *ins-1* is not expressed by AWC, suggesting that it acts as an endocrine signal from another cell type. To ask where *ins-1* acts to regulate lawn avoidance, we used a Cre-Lox intersectional strategy to delete *ins-1* from different cell types. Deleting *ins-1* from the intestine resulted in lawn avoidance defects comparable to those of *ins-1* null mutants, but deleting *ins-1* from several neuronal cell types did not affect lawn avoidance, consistent with an intestinal site of action (Figures 5B and S6D).

To monitor INS-1 peptide release, we used a split GFP system in which a GFP1-10 fragment was expressed on the surface of neurons, and the GFP11 peptide was fused to the C-terminus of INS-1.^62^ Animals with the modified *ins-1::GFP11* expressed at its endogenous locus had normal PA14 lawn avoidance (Figure S6E). This fragment assembled with the GFP1-10 fragment to yield reconstituted fluorescence in the nerve ring (Figure 5C), suggesting that the tagged INS-1 peptide is biologically active and secreted. GFP signals were significantly increased after animals were exposed to PA14, but not Δ*phz* or *E. coli* bacteria (Figure 5D). Thus INS-1 expression or secretion may be increased by phenazine-dependent PA14 signals.

Multiple *C. elegans* insulin-related peptides signal through a single broadly-expressed insulin receptor gene, *daf-2*.^63^ Null alleles of *daf-2* are sterile or developmentally arrested, but two *daf-2* mutations that affect different splice forms, *pe1230* and *pe2722*,^64^ resulted in PA14 lawn avoidance defects resembling those of *ins-1* mutants (Figure 5E). Using FLP-FRT recombination to delete *daf-2* from specific cell types,^65^ we observed lawn avoidance defects when *daf-2* was deleted from *tax-4*-expressing sensory neurons or specifically from ASI sensory neurons, but not when *daf-2* was deleted from AWC neurons (Figures 5E and S6F).

To further ask whether *ins-1* or *daf-2* might be elements of pyocyanin sensitization, we examined pyocyanin-induced AWC^ON^ calcium responses and found that *ins-1* or *daf-2c* mutants had reduced AWC^ON^ responses to pyocyanin (Figures 5F and 5G). Similar reduced AWC^ON^ responses to pyocyanin were observed after exposure to *Δphz* bacteria instead of wild-type PA14, consistent with a diminished sensitizing signal in the *Δphz* strain (Figures S6G and S6H).

Together, these results implicate the insulin-related peptide INS-1 and its receptor DAF-2 in AWC^ON^-dependent lawn avoidance and its sensitization by phenazine-associated signals, through indirect action from the intestine *(ins-1*), ASI neurons *(daf-2)* and possibly other cells (*daf-2)*. We note that the genetic analysis may be incomplete; the *daf-2* mutations were not null alleles, and *C. elegans* has forty insulin genes that can act cooperatively or antagonistically with one another. While single mutants in *ins-7, ins-6, ins-20*, and *ins-11* did not affect lawn avoidance in this assay (Figure S6I), they do contribute to other pathogen-relevant responses,^28,66–68^ and might have overlapping functions with *ins-1*.

### An insulin-TGF-β signaling relay promotes AWC pyocyanin responses and lawn avoidance

The ASI neurons express *daf-7,* a TGF-β-related cytokine required for lawn avoidance.^1,11^ PA14 exposure increases *daf-7* expression in both ASI and ASJ neurons; in ASJ, *daf-7* is induced by the phenazine PCN.^1,11^ The TGF-β receptor type 1 subunit DAF-1 is also required for lawn avoidance, and this avoidance defect can be rescued by *daf-1* expression in RIM and RIC neurons.^1^ We found that *daf-1* rescue in AWC neurons was also sufficient to rescue lawn avoidance (Figure 6A).

**Figure 6.**
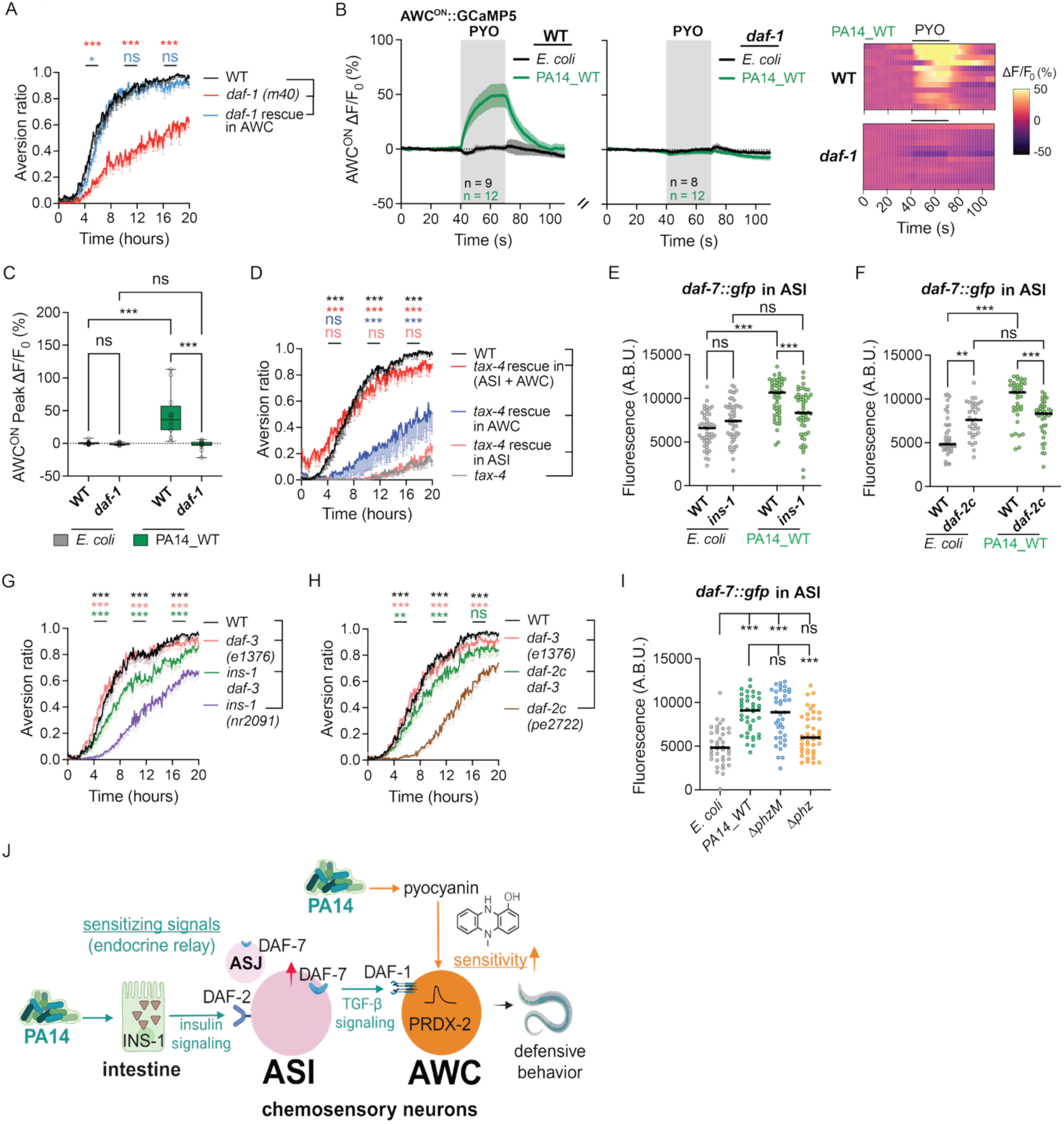
An insulin-TGF-β signaling relay acts in AWC neurons to modulate pathogen avoidance and pyocyanin responses. (A) The *daf-1* gene encodes a TGF-β type I receptor that is expressed in AWC neurons and in other cells.^49^ Rescue of *daf-1* in AWC neurons fully restored pathogen avoidance. (B) Loss of *daf-1* abolished AWC^ON^ calcium responses to pyocyanin (200 µM) after pathogen exposure. Wild-type animals were tested in parallel. Left panels, average responses; right panel, heat map of all responses for animals exposed to PA14. In GCaMP traces, light grey shading indicates the 30 s stimulus pulse, lines represent mean response, and shaded area indicates SEM. In heatmaps, each row indicates the response from an individual animal. (C) Quantification of peak changes in fluorescence intensity from (B). Each data point represents an individual animal, and figures show median, first and third quantile, and Min to Max whiskers. ns, not significant, ***P<0.001. P values were derived from Two-way ANOVA with Tukey’s multiple comparisons test. (D) Expression of *tax-4* in AWC neurons partially restored lawn avoidance in *tax-4* mutants and expression in both ASI and AWC neurons fully restored lawn avoidance (n=9-12 for each genotype). (E-F) Induction of *daf-7::gfp* in ASI neurons after a 16 hour PA14 exposure was greatly reduced in *ins-1* (E) and *daf-2c* (F) mutants. (Panel E, for WT, *E. coli*, n=48, PA14, n=50; for *ins-1, E. coli*, n=51, PA14, n=54; Panel F, for WT, *E. coli*, n=38, PA14, n=37; for *daf-2c, E. coli*, n=34, PA14, n=41). (G-H) *daf-3* mutations suppressed the lawn avoidance defects of *ins-1* (G) and *daf-2c* (H) mutants (n=12-18 across genotypes). For A, D, G and H, behavioral traces were shown as mean of all replicates (n), with SEM and quantification performed by averaging aversion ratios across genotypes at 4-6 hours, 10-12 hours and 16-18 hours. ns, not significant, *P<0.05, **P<0.01, ***P<0.001 by one-way ANOVA corrected by Dunnett’s multiple comparisons test. (I) Reduced induction of *daf-7::gfp* in ASI neurons after exposure to Δ*phz* strains, compared to PA14 or Δ*phzM*; *E. coli* is included as a control. 39-42 animals were quantified for each condition. For E, F and I, each data point indicates GFP fluorescence in individual animals acquired from at least two independent assays. In each animal, *daf-7::gfp* fluorescence intensity was measured in both ASI and ASJ neurons; ASJ neurons are presented in Figure S7C-E). Results are shown with median. ns, not significant, **P<0.01, ***P<0.001 by two-way ANOVA corrected by Tukey’s multiple comparisons test (E, F) or one-way ANOVA corrected by Tukey’s multiple comparisons test (I). (J) Internal signals remodel sensory responses to signals from bacterial pathogens. The AWC^ON^ calcium response to PA14-derived pyocyanin is enhanced by sensitizing signals that engage the insulin *ins-1* in the intestine, its receptor *daf-2* in ASI neurons (and possibly other cells), induction of TGF-β *daf-7*, and signaling to the TGF-β receptor *daf-1* in AWC neurons, thereby promoting lawn avoidance. *daf-7* is also induced in ASJ neurons by the PA14 metabolites PCN and pyochelin.^1^ This model figure was created with BioRender (www.app.biorender.com).

A mutation in *daf-1* eliminated AWC^ON^ calcium responses to pyocyanin (Figures 6B-6C) without affecting responses to isoamyl alcohol (Figures S7A and S7B). This result suggests that *daf-7/daf-1* signaling could contribute to AWC pyocyanin sensitization. In agreement with this possibility, *daf-7* has been shown to regulate the expression of specific chemoreceptor genes in AWC and other neurons.^69,70^

ASI neurons, like AWC neurons, signal through the cGMP-dependent channel encoded by *tax-4*.^71–73^ Lawn avoidance in *tax-4* mutants was partly rescued by *tax-4* expression in AWC neurons and fully rescued by expression in both ASI and AWC neurons (Figures 2B and 6D). *tax-4* expression in ASI alone did not affect lawn avoidance, suggesting that ASI recruits AWC to affect this behavior (Figures 2B and 6D).

To further examine the relationship between *ins-1/daf-2* and *daf-7*, we examined expression of a *daf-7::GFP* reporter gene. In agreement with previous results,^1^ *daf-7* expression was significantly increased in ASI neurons and ASJ neurons after PA14 exposure. This induction was greatly diminished in *ins-1* (Figures 6E and S7C) and *daf-2* mutants (Figures 6F and S7D); *ins-1* or *daf-2* did not affect baseline expression of *daf-7* on *E. coli.* These results implicate insulin signaling in *daf-7* upregulation by PA14.

To support the molecular relationship between insulin mutants and *daf-7* expression, we examined their genetic epistasis. The primary target of the *daf-7/daf-1* TGF-β signaling pathway is the transcription factor encoded by *daf-3,* which is inhibited by *daf-7/daf-1* signaling.^1^ *daf-3* mutations suppressed the lawn avoidance defects of *ins-1* (Figure 6G) and *daf-2* mutants (Figure 6H), consistent with a function for *daf-7/daf-3* downstream of *ins-1* and *daf-2* genes.

Returning to the observation that sensitization of the AWC^ON^ pyocyanin response is absent in PA14 Δ*phz* mutants, we found that Δ*phz* strains were severely compromised in their ability to induce *daf-7* expression in ASI and ASJ neurons (Figures 6I and S7E). Collectively, these findings indicate that PA14-derived phenazines act through the insulin *ins-1* in the intestine, its receptor *daf-2* in ASI neurons, induction of the TGF-β *daf-7,* and signaling to the TGF-β receptor *daf-1* in AWC^ON^ to sensitize AWC^ON^ pyocyanin responses and lawn avoidance (Figure 6J).

## Discussion

### Pathogen-driven changes in host internal states modify sensory responses and defensive behaviors

Experience-dependent learning can be initiated by physiological cues that modify the nervous system. We find that these changes can be tuned to a specific context: exposing *C. elegans* to the pathogen PA14 remodels sensory behavior to elicit robust avoidance of a PA14 toxin, pyocyanin. The avoidance behavior relies upon the AWC^ON^ chemosensory neuron, which only becomes pyocyanin-sensitive after prior pathogen exposure. Sensitization to pyocyanin is induced by phenazine metabolites from the pathogen that trigger an intestinal insulin signal, which in turn regulates neuronal TGF-β cytokines to alter sensory neuron responses and behavior. The role of the AWC^ON^ neuron in pyocyanin detection and avoidance is consistent with its role in chemotaxis behavior, while the sensitizing role of the TGF-β cytokine DAF-7 is consistent with its role in transcriptional regulation in AWC^ON^ and other neurons.^69,70^

These results add to evidence that sensory neurons can dynamically change their selectivity based on environmental cues. For example, in *C. elegans,* AWC^OFF^ neurons invert their calcium responses to certain attractive odors depending on the chemical context, switching the resulting behavioral valence from attraction to avoidance.^48,52^ This phenomenon resembles the sensitization of pyocyanin responses in AWC^ON^ neurons in its requirement for a specific guanylate cyclase, *daf-11* for the AWC^ON^ pyocyanin response and *gcy-12* for odor inversion in AWC^OFF^.^52^ Sensory remodeling is observed in other contexts as well. PA14 induces expression of the pheromone receptor STR-44 in AWA neurons to remodel social behavior,^20^ and either fasting or pathogen exposure can alter chemosensory GPCR expression and sensory responses to food odors.^74^ Fasting also modifies AWC sensory responses to temperature through *ins-1* release from the intestine^75^, as well as *ins-32* release from ASI neurons.^76^ The internal state changes responsible for these neuronal alterations may involve elements of the endocrine relays described here.

Pathogens can also remodel the mammalian olfactory system, albeit in less specific ways; the olfactory anosmia observed after SARS-CoV-2 infection is associated with large-scale downregulation of olfactory receptor gene expression in sensory neurons.^77^

### A peroxiredoxin mediates toxin sensing

Pyocyanin-induced AWC^ON^ activation requires the peroxiredoxin PRDX-2, which may represent one component of a pyocyanin receptor. PRDX-2 acts as a co-receptor for LITE-1 and GUR-3 channels in light and hydrogen peroxide avoidance,^58,60^ but these channels are not required for AWC^ON^ detection of pyocyanin or pathogen avoidance. The specific detection of pyocyanin by AWC^ON^ neurons at physiological concentrations suggests that it has a distinct receptor whose expression is induced by the sensitizing signal. This receptor might be a G protein-coupled receptor or a receptor guanylate cyclase, as the G protein subunit ODR-3 and cGMP are required for pyocyanin avoidance. We speculate that PRDX-2 could activate this co-receptor by direct oxidation, since its catalytic residues are required for its function.

In addition to its role in light-dependent avoidance of high pyocyanin concentrations and hydrogen peroxide,^22,23,58,60^ *prdx-2* regulates ROS-dependent neuropeptide signaling and peripheral mitochondrial stress responses in AWC neurons,^78^ and ROS/redox signaling has broader roles in neuropeptide secretion, inter-tissue communication,^79,80^ foraging behavior,^22,23^ and sensory behavior.^81^ Mammalian peroxiredoxin-2 (Prx2) oxidizes the transcription factor STAT3 to form a redox relay for peroxide signaling;^82^ and peroxiredoxin 1 (Prdx1) regulates neuronal differentiation in the spinal cord through thiol-redox-dependent activation of GDE2, a six-transmembrane protein.^83^ All of these provide examples by which peroxiredoxins affect neuronal activity.

### An endocrine relay modulates brain functions

Endocrine signaling provides a mechanism for communication between neurons and non-neuronal tissues. In mammals, signals such as Growth Differentiation Factor 15 (GDF15), serotonin, and Calcitonin Gene-Related Peptide (CGRP) are released by non-neuronal tissues and signal to the nervous system to trigger behavioral aversion.^4,5,84^ We found that in *C. elegans,* an insulin-TGF-β relay modulates sensory responses to a bacterial toxin and associated defensive behaviors. The same TGF-β signals and an overlapping set of insulins regulate resistance to hydrogen peroxide, suggesting a broader role in toxin responses.^85^ Insulin can enhance TGF-β signaling in mammals as well.^86^ TGF-β is best known for its roles in immune regulation and tissue homeostasis,^87^ but it can also influence the expression of genes involved in neuronal function and sensory signaling,^70,88^ suggesting that this pathway may represent an underappreciated link between peripheral physiological states and neural functions.

The insulin to TGF-β/*daf-7* relay that sensitizes AWC^ON^ pyocyanin responses acts through a transcription factor*, daf-3*, suggesting that it alters gene expression in AWC^ON^. In agreement with this possibility, *daf-7* TGF-β regulates the expression of specific chemoreceptor genes in AWC and other neurons.^69,70^ *prdx-2* expression in AWC neurons does not increase after pathogen exposure, suggesting that the AWC transcriptional pathway regulates another gene, potentially the proposed pyocyanin receptor that interacts with PRDX-2.

The induction of insulin-TGF-β signaling requires one or more phenazines produced by PA14. Phenazines are a large family of secondary metabolites that affect cellular respiration, redox homeostasis, and iron and energy metabolism in animal cells.^37^ Their regulation of insulin signaling and INS-1 release may be initiated by mitochondria, whose redox state and unfolded protein responses are disrupted by phenazines, or by lysosome-related organelles, which activate the TIR-1/PMK-1 innate immunity pathway upon exposure to pyocyanin.^39^ Like phenazines, hydrogen peroxide generates mitochondrial stress and redox stress in *C. elegans*, and the response to both of pathogens and peroxides requires PRDX-2, TGF-β signaling, and insulin signaling.^38,60,85^ However, the specific roles of these genes and their cellular sites of action differ between the pathogen response and peroxide responses, so the endocrine pathways are not identical.

While the results presented here provide a framework for the endocrine relay, additional neurons are likely to be involved. We found that the pathogen response relies upon intestinal INS-1 signaling to ASI neurons, but other insulins and targets may also play a role. Groups of insulins act cooperatively in other contexts^85^; for example, fasting increases INS-1 signaling to modulate AWC responses to temperature,^75^ and fasting also triggers intestinal signaling to ASI through a second insulin, INS-7.^89^ ASI neurons promote PA14 avoidance^47^ and we found that their insulin-dependent expression of *daf-7* induces pyocyanin sensitivity in AWC^ON^. However, PA14 increases *daf-7* expression in both ASI and ASJ neurons in an insulin-dependent fashion, and ASJ neurons also have a role in the pathogen response.^1^ ASJ neurons directly detect the PA14 metabolites PCN (a phenazine) and pyochelin^1,25^, and drive behavioral arousal^90^, which could contribute to lawn avoidance along with avoidance of pyocyanin. Among the molecules studied here, the guanylate cyclase gene *gcy-12* also regulates *daf-7* expression in ASJ neurons.^25^ Finally, the DAF-7 receptor DAF-1 can function either in AWC^ON^ or in RIC/RIM neurons to promote lawn avoidance,^1^ and acts in distributed circuits in other endocrine functions as well.^73,85^ Similarly, the neuropeptide receptor DMSR-7 can function either in RIC/RIM neurons or in AVK neurons to promote lawn avoidance.^11^

Together, these observations support a model in which pathogen-induced peripheral signals remodel chemosensory neurons so that subsequent encounters with pathogen-derived toxins are interpreted as aversive cues, providing a mechanism by which internal states and pathogen experience are integrated into a rapid behavioral defense.

### Limitations of the study

Pathogen avoidance behavior is sensitive to assay conditions and bacterial physiology, and these observations may not generalize to all conditions. *C. elegans* responds to bacterial nutrients, toxins, and infection, as well as sensory cues, and changing any of these factors could change the behavioral response and its genetic requirements. Endocrine signaling is inherently interconnected, with parallel pathways, feedback regulation, and compensatory mechanisms potentially obscuring the relationship between an individual signaling component and complex phenotypes. Thus, genetic perturbations of a single endocrine pathway can identify parts of a broader signaling network but are not evidence for a simple linear pathway.

## STAR★METHODS

### KEY RESOURCES TABLE

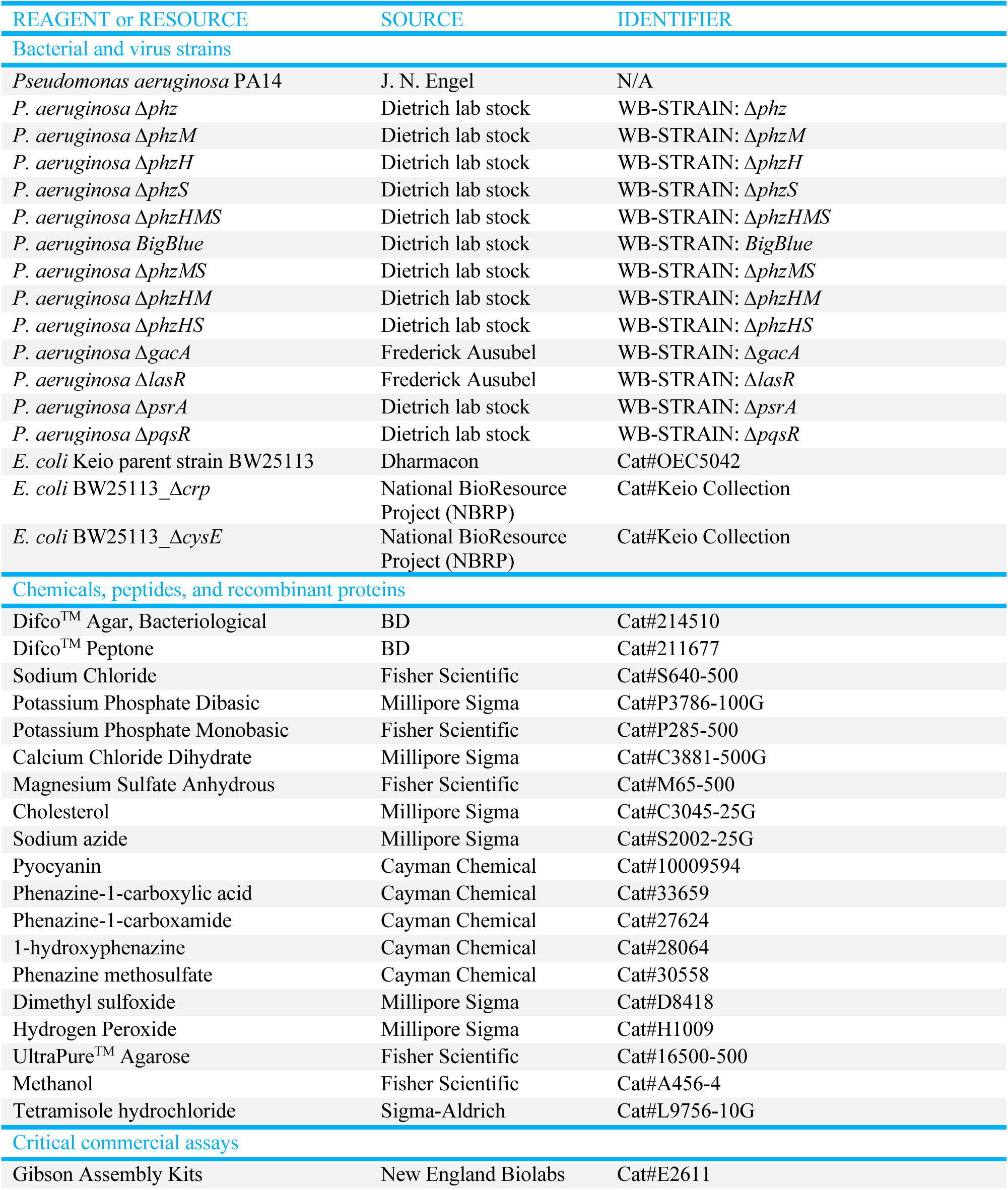
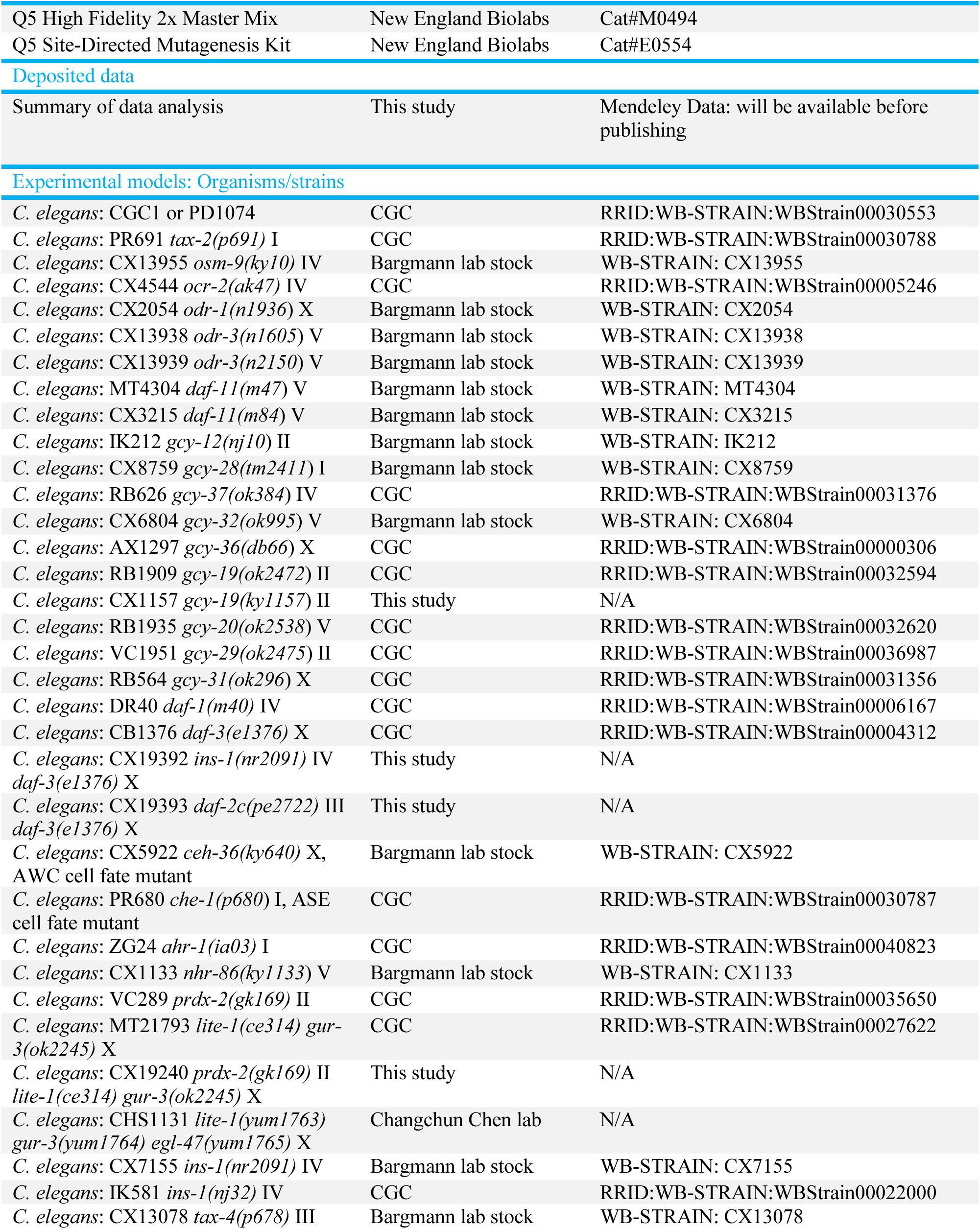
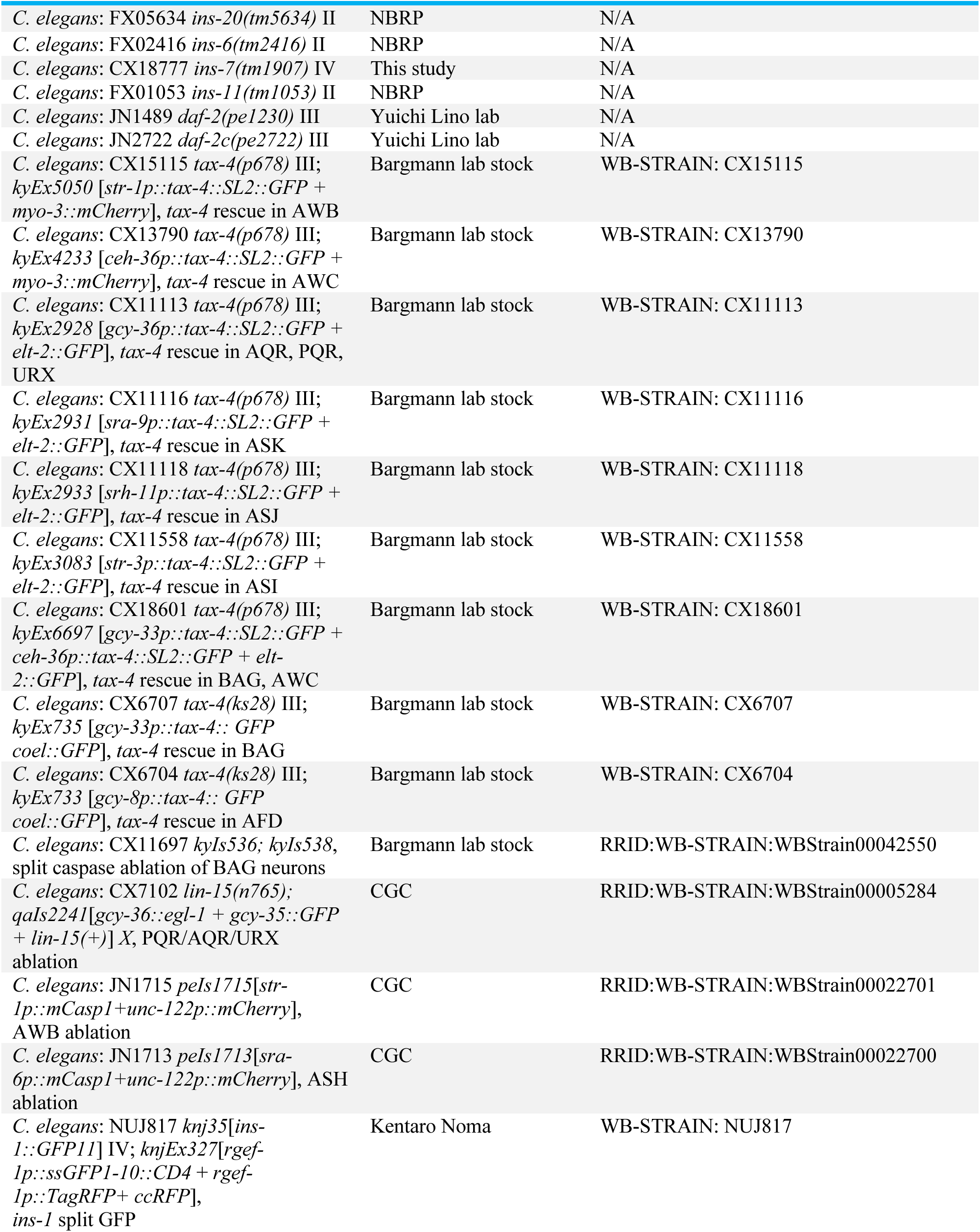
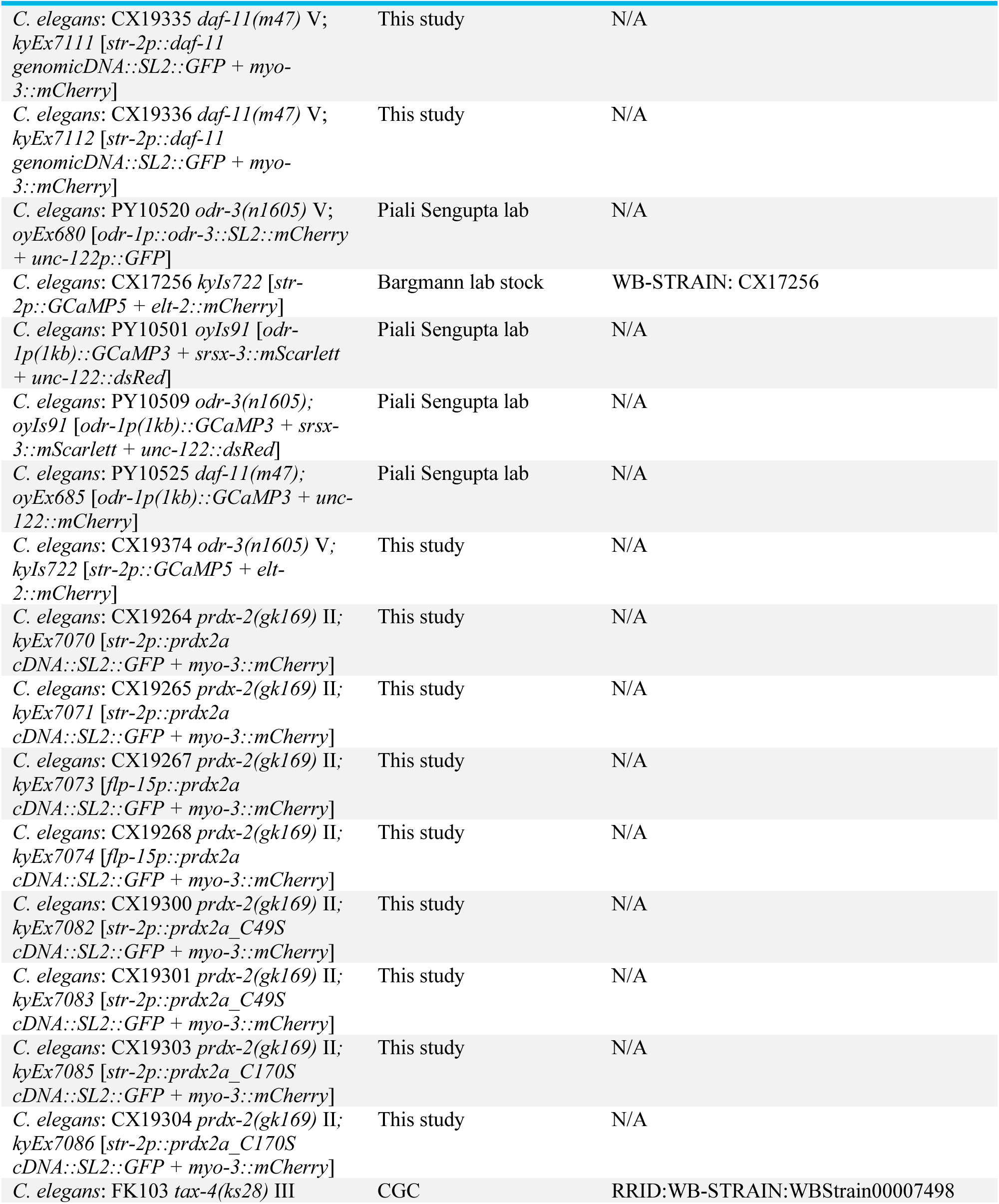
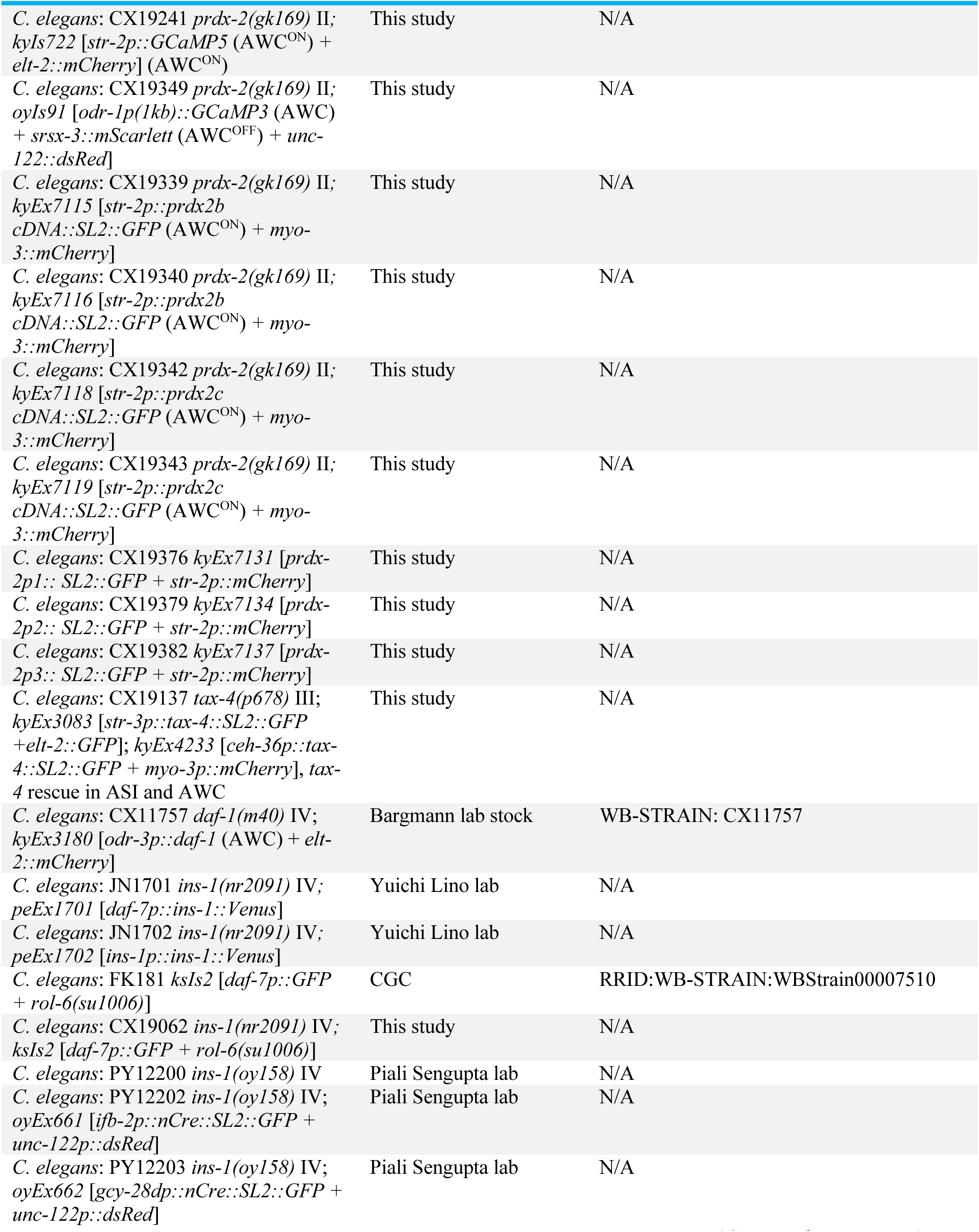
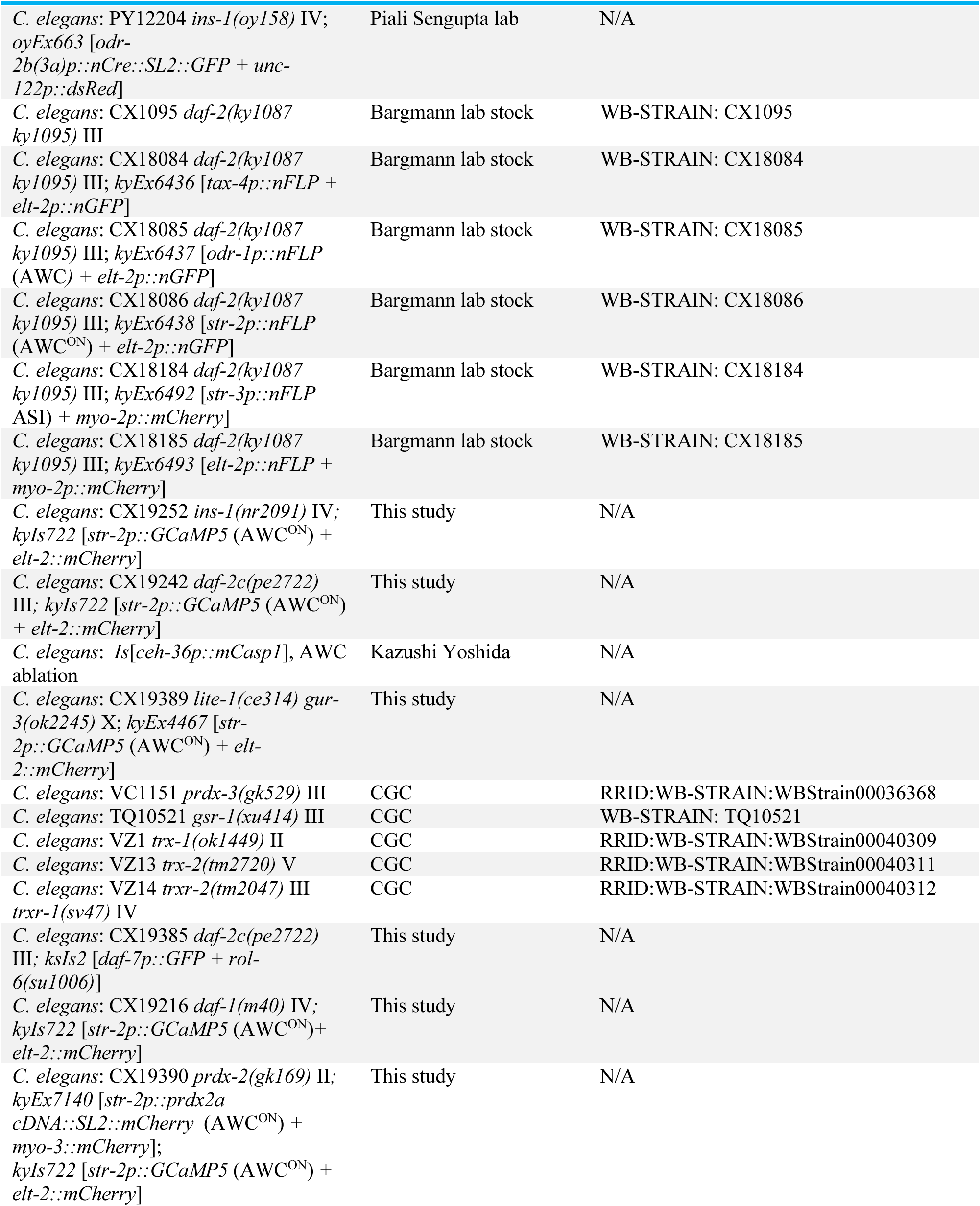
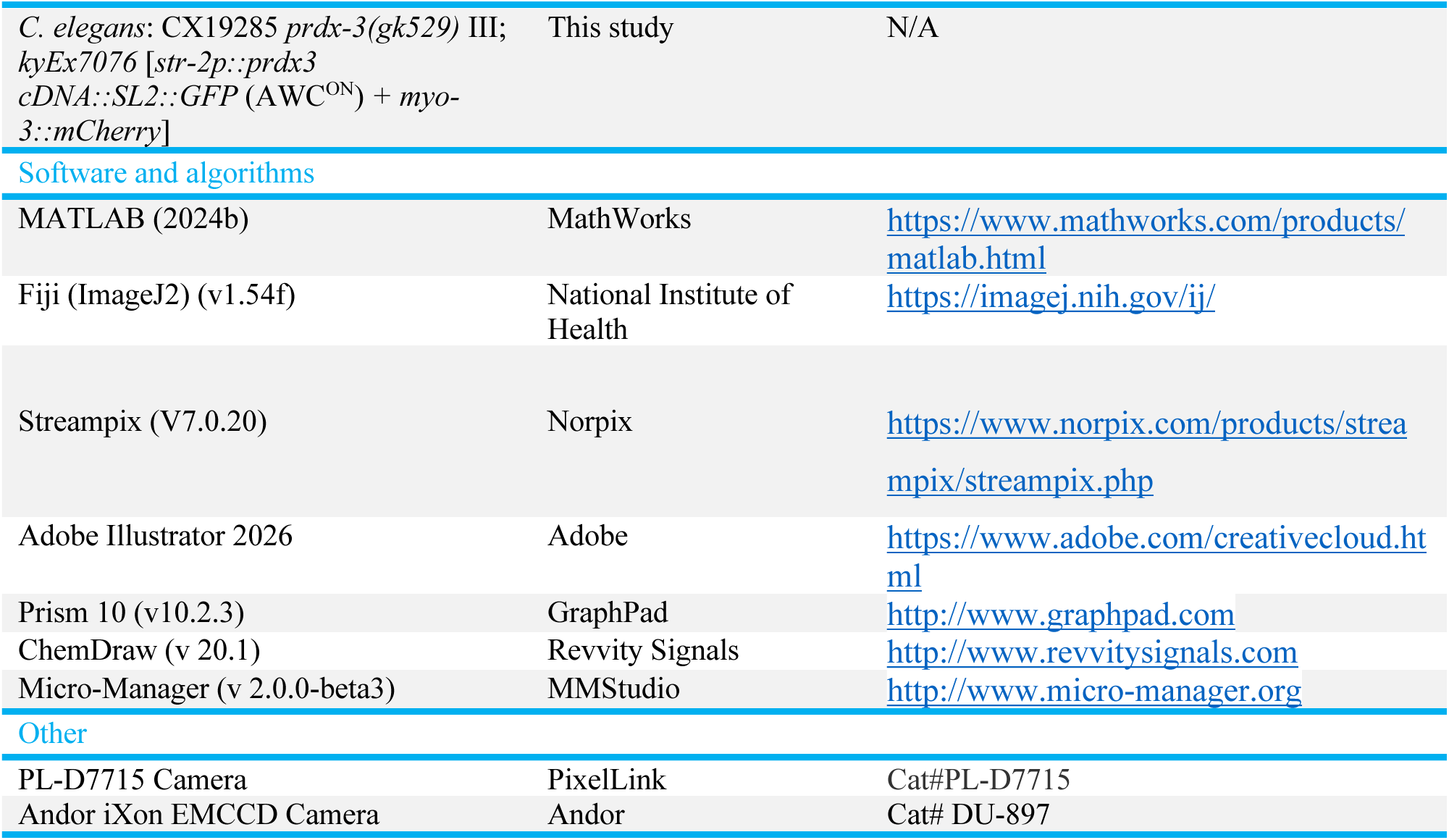

| REAGENT or RESOURCE | SOURCE | IDENTIFIER |
|---|---|---|
| Bacterial and virus strains |  |  |
| *Pseudomonas aeruginosa* PA14 | J. N. Engel | N/A |
| *P. aeruginosa* Δ*phz* | Dietrich lab stock | WB-STRAIN: Δ*phz* |
| *P. aeruginosa* Δ*phzM* | Dietrich lab stock | WB-STRAIN: Δ*phzM* |
| *P. aeruginosa* Δ*phzH* | Dietrich lab stock | WB-STRAIN: Δ*phzH* |
| *P. aeruginosa* Δ*phzS* | Dietrich lab stock | WB-STRAIN: Δ*phzS* |
| *P. aeruginosa* Δ*phzHMS* | Dietrich lab stock | WB-STRAIN: Δ*phzHMS* |
| *P. aeruginosa BigBlue* | Dietrich lab stock | WB-STRAIN: *BigBlue* |
| *P. aeruginosa* Δ*phzMS* | Dietrich lab stock | WB-STRAIN: Δ*phzMS* |
| *P. aeruginosa* Δ*phzHM* | Dietrich lab stock | WB-STRAIN: Δ*phzHM* |
| *P. aeruginosa* Δ*phzHS* | Dietrich lab stock | WB-STRAIN: Δ*phzHS* |
| *P. aeruginosa* Δ*gacA* | Frederick Ausubel | WB-STRAIN: Δ*gacA* |
| *P. aeruginosa* Δ*lasR* | Frederick Ausubel | WB-STRAIN: Δ*lasR* |
| *P. aeruginosa* Δ*psrA* | Dietrich lab stock | WB-STRAIN: Δ*psrA* |
| *P. aeruginosa* Δ*pqsR* | Dietrich lab stock | WB-STRAIN: Δ*pqsR* |
| *E. coli* Keio parent strain BW25113 | Dharmacon | Cat#OEC5042 |
| *E. coli* BW25113_Δ*crp* | National BioResource Project (NBRP) | Cat#Keio Collection |
| *E. coli* BW25113_Δ*cysE* | National BioResource Project (NBRP) | Cat#Keio Collection |
| Chemicals, peptides, and recombinant proteins |  |  |
| Difco<sup>TM</sup> Agar, Bacteriological | BD | Cat#214510 |
| Difco<sup>TM</sup> Peptone | BD | Cat#211677 |
| Sodium Chloride | Fisher Scientific | Cat#S640-500 |
| Potassium Phosphate Dibasic | Millipore Sigma | Cat#P3786-100G |
| Potassium Phosphate Monobasic | Fisher Scientific | Cat#P285-500 |
| Calcium Chloride Dihydrate | Millipore Sigma | Cat#C3881-500G |
| Magnesium Sulfate Anhydrous | Fisher Scientific | Cat#M65-500 |
| Cholesterol | Millipore Sigma | Cat#C3045-25G |
| Sodium azide | Millipore Sigma | Cat#S2002-25G |
| Pyocyanin | Cayman Chemical | Cat#10009594 |
| Phenazine-1-carboxylic acid | Cayman Chemical | Cat#33659 |
| Phenazine-1-carboxamide | Cayman Chemical | Cat#27624 |
| 1-hydroxyphenazine | Cayman Chemical | Cat#28064 |
| Phenazine methosulfate | Cayman Chemical | Cat#30558 |
| Dimethyl sulfoxide | Millipore Sigma | Cat#D8418 |
| Hydrogen Peroxide | Millipore Sigma | Cat#H1009 |
| UltraPure<sup>TM</sup> Agarose | Fisher Scientific | Cat#16500-500 |
| Methanol | Fisher Scientific | Cat#A456-4 |
| Tetramisole hydrochloride | Sigma-Aldrich | Cat#L9756-10G |
| Critical commercial assays |  |  |
| Gibson Assembly Kits | New England Biolabs | Cat#E2611 |
| Q5 High Fidelity 2x Master Mix | New England Biolabs | Cat#M0494 |
| Q5 Site-Directed Mutagenesis Kit | New England Biolabs | Cat#E0554 |
| Deposited data |  |  |
| Summary of data analysis | This study | Mendeley Data: will be available before publishing |
| Experimental models: Organisms/strains |  |  |
| *C. elegans*: CGC1 or PD1074 | CGC | RRID:WB-STRAIN:WBStrain00030553 |
| *C. elegans*: PR691 *tax-2(p691)* I | CGC | RRID:WB-STRAIN:WBStrain00030788 |
| *C. elegans*: CX13955 *osm-9(ky10)* IV | Bargmann lab stock | WB-STRAIN: CX13955 |
| *C. elegans*: CX4544 *ocr-2(ak47)* IV | CGC | RRID:WB-STRAIN:WBStrain00005246 |
| *C. elegans*: CX2054 *odr-1(n1936*) X | Bargmann lab stock | WB-STRAIN: CX2054 |
| *C. elegans*: CX13938 *odr-3(n1605*) V | Bargmann lab stock | WB-STRAIN: CX13938 |
| *C. elegans*: CX13939 *odr-3(n2150*) V | Bargmann lab stock | WB-STRAIN: CX13939 |
| *C. elegans*: MT4304 *daf-11(m47*) V | Bargmann lab stock | WB-STRAIN: MT4304 |
| *C. elegans*: CX3215 *daf-11(m84*) V | Bargmann lab stock | WB-STRAIN: CX3215 |
| *C. elegans*: IK212 *gcy-12(nj10*) II | Bargmann lab stock | WB-STRAIN: IK212 |
| *C. elegans*: CX8759 *gcy-28(tm2411*) I | Bargmann lab stock | WB-STRAIN: CX8759 |
| *C. elegans*: RB626 *gcy-37(ok384*) IV | CGC | RRID:WB-STRAIN:WBStrain00031376 |
| *C. elegans*: CX6804 *gcy-32(ok995*) V | Bargmann lab stock | WB-STRAIN: CX6804 |
| *C. elegans*: AX1297 *gcy-36(db66*) X | CGC | RRID:WB-STRAIN:WBStrain00000306 |
| *C. elegans*: RB1909 *gcy-19(ok2472*) II | CGC | RRID:WB-STRAIN:WBStrain00032594 |
| *C. elegans*: CX1157 *gcy-19(ky1157*) II | This study | N/A |
| *C. elegans*: RB1935 *gcy-20(ok2538*) V | CGC | RRID:WB-STRAIN:WBStrain00032620 |
| *C. elegans*: VC1951 *gcy-29(ok2475*) II | CGC | RRID:WB-STRAIN:WBStrain00036987 |
| *C. elegans*: RB564 *gcy-31(ok296*) X | CGC | RRID:WB-STRAIN:WBStrain00031356 |
| *C. elegans*: DR40 *daf-1(m40)* IV | CGC | RRID:WB-STRAIN:WBStrain00006167 |
| *C. elegans*: CB1376 *daf-3(e1376)* X | CGC | RRID:WB-STRAIN:WBStrain00004312 |
| *C. elegans*: CX19392 *ins-1(nr2091)* IV *daf-3(e1376)* X | This study | N/A |
| *C. elegans*: CX19393 *daf-2c(pe2722)* III *daf-3(e1376)* X | This study | N/A |
| *C. elegans*: CX5922 *ceh-36(ky640)* X, AWC cell fate mutant | Bargmann lab stock | WB-STRAIN: CX5922 |
| *C. elegans*: PR680 *che-1(p680*) I, ASE cell fate mutant | CGC | RRID:WB-STRAIN:WBStrain00030787 |
| *C. elegans*: ZG24 *ahr-1(ia03)* I | CGC | RRID:WB-STRAIN:WBStrain00040823 |
| *C. elegans*: CX1133 *nhr-86(ky1133*) V | Bargmann lab stock | WB-STRAIN: CX1133 |
| *C. elegans*: VC289 *prdx-2(gk169)* II | CGC | RRID:WB-STRAIN:WBStrain00035650 |
| *C. elegans*: MT21793 *lite-1(ce314) gur-3(ok2245)* X | CGC | RRID:WB-STRAIN:WBStrain00027622 |
| *C. elegans*: CX19240 *prdx-2(gk169)* II *lite-1(ce314) gur-3(ok2245)* X | This study | N/A |
| *C. elegans*: CHS1131 *lite-1(yum1763) gur-3(yum1764) egl-47(yum1765)* X | Changchun Chen lab | N/A |
| *C. elegans*: CX7155 *ins-1(nr2091)* IV | Bargmann lab stock | WB-STRAIN: CX7155 |
| *C. elegans*: IK581 *ins-1(nj32)* IV | CGC | RRID:WB-STRAIN:WBStrain00022000 |
| *C. elegans*: CX13078 *tax-4(p678)* III | Bargmann lab stock | WB-STRAIN: CX13078 |
| *C. elegans*: FX05634 *ins-20(tm5634)* II | NBRP | N/A |
| *C. elegans*: FX02416 *ins-6(tm2416)* II | NBRP | N/A |
| *C. elegans*: CX18777 *ins-7(tm1907)* IV | This study | N/A |
| *C. elegans*: FX01053 *ins-11(tm1053)* II | NBRP | N/A |
| *C. elegans*: JN1489 *daf-2(pe1230)* III | Yuichi Lino lab | N/A |
| *C. elegans*: JN2722 *daf-2c(pe2722)* III | Yuichi Lino lab | N/A |
| *C. elegans*: CX15115 *tax-4(p678)* III; *kyEx5050* [*str-1p::tax-4::SL2::GFP + myo-3::mCherry*], *tax-4* rescue in AWB | Bargmann lab stock | WB-STRAIN: CX15115 |
| *C. elegans*: CX13790 *tax-4(p678)* III; *kyEx4233* [*ceh-36p::tax-4::SL2::GFP + myo-3::mCherry*], *tax-4* rescue in AWC | Bargmann lab stock | WB-STRAIN: CX13790 |
| *C. elegans*: CX11113 *tax-4(p678)* III; *kyEx2928* [*gcy-36p::tax-4::SL2::GFP + elt-2::GFP*], *tax-4* rescue in AQR, PQR, URX | Bargmann lab stock | WB-STRAIN: CX11113 |
| *C. elegans*: CX11116 *tax-4(p678)* III; *kyEx2931* [*sra-9p::tax-4::SL2::GFP + elt-2::GFP*], *tax-4* rescue in ASK | Bargmann lab stock | WB-STRAIN: CX11116 |
| *C. elegans*: CX11118 *tax-4(p678)* III; *kyEx2933* [*srh-11p::tax-4::SL2::GFP + elt-2::GFP*], *tax-4* rescue in ASJ | Bargmann lab stock | WB-STRAIN: CX11118 |
| *C. elegans*: CX11558 *tax-4(p678)* III; *kyEx3083* [*str-3p::tax-4::SL2::GFP + elt-2::GFP*], *tax-4* rescue in ASI | Bargmann lab stock | WB-STRAIN: CX11558 |
| *C. elegans*: CX18601 *tax-4(p678)* III; *kyEx6697* [*gcy-33p::tax-4::SL2::GFP + ceh-36p::tax-4::SL2::GFP + elt-2::GFP*], *tax-4* rescue in BAG, AWC | Bargmann lab stock | WB-STRAIN: CX18601 |
| *C. elegans*: CX6707 *tax-4(ks28)* III; *kyEx735* [*gcy-33p::tax-4:: GFP coel::GFP*], *tax-4* rescue in BAG | Bargmann lab stock | WB-STRAIN: CX6707 |
| *C. elegans*: CX6704 *tax-4(ks28)* III; *kyEx733* [*gcy-8p::tax-4:: GFP coel::GFP*], *tax-4* rescue in AFD | Bargmann lab stock | WB-STRAIN: CX6704 |
| *C. elegans*: CX11697 *kyIs536; kyIs538*, split caspase ablation of BAG neurons | Bargmann lab stock | RRID:WB-STRAIN:WBStrain00042550 |
| *C. elegans*: CX7102 *lin-15(n765); qaIs2241*[*gcy-36::egl-1 + gcy-35::GFP + lin-15(+)*] *X*, PQR/AQR/URX ablation | CGC | RRID:WB-STRAIN:WBStrain00005284 |
| *C. elegans*: JN1715 *peIs1715*[*str-1p::mCasp1+unc-122p::mCherry*], AWB ablation | CGC | RRID:WB-STRAIN:WBStrain00022701 |
| *C. elegans*: JN1713 *peIs1713*[*sra-6p::mCasp1+unc-122p::mCherry*], ASH ablation | CGC | RRID:WB-STRAIN:WBStrain00022700 |
| *C. elegans*: NUJ817 *knj35*[*ins-1::GFP11*] IV; *knjEx327*[*rgef-1p::ssGFP1-10::CD4 + rgef-1p::TagRFP+ ccRFP*],<br>*ins-1* split GFP | Kentaro Noma | WB-STRAIN: NUJ817 |
| *C. elegans*: CX19335 *daf-11(m47)* V; *kyEx7111* [*str-2p::daf-11 genomicDNA::SL2::GFP + myo-3::mCherry*] | This study | N/A |
| *C. elegans*: CX19336 *daf-11(m47)* V; *kyEx7112* [*str-2p::daf-11 genomicDNA::SL2::GFP + myo-3::mCherry*] | This study | N/A |
| *C. elegans*: PY10520 *odr-3(n1605)* V; *oyEx680* [*odr-1p::odr-3::SL2::mCherry + unc-122p::GFP*] | Piali Sengupta lab | N/A |
| *C. elegans*: CX17256 *kyIs722* [*str-2p::GCaMP5 + elt-2::mCherry*] | Bargmann lab stock | WB-STRAIN: CX17256 |
| *C. elegans*: PY10501 *oyIs91* [*odr-1p(1kb)::GCaMP3 + srsx-3::mScarlett + unc-122::dsRed*] | Piali Sengupta lab | N/A |
| *C. elegans*: PY10509 *odr-3(n1605); oyIs91* [*odr-1p(1kb)::GCaMP3 + srsx-3::mScarlett + unc-122::dsRed*] | Piali Sengupta lab | N/A |
| *C. elegans*: PY10525 *daf-11(m47); oyEx685* [*odr-1p(1kb)::GCaMP3 + unc-122::mCherry*] | Piali Sengupta lab | N/A |
| *C. elegans*: CX19374 *odr-3(n1605)* V*; kyIs722* [*str-2p::GCaMP5 + elt-2::mCherry*] | This study | N/A |
| *C. elegans*: CX19264 *prdx-2(gk169)* II*; kyEx7070* [*str-2p::prdx2a cDNA::SL2::GFP + myo-3::mCherry*] | This study | N/A |
| *C. elegans*: CX19265 *prdx-2(gk169)* II*; kyEx7071* [*str-2p::prdx2a cDNA::SL2::GFP + myo-3::mCherry*] | This study | N/A |
| *C. elegans*: CX19267 *prdx-2(gk169)* II*; kyEx7073* [*flp-15p::prdx2a cDNA::SL2::GFP + myo-3::mCherry*] | This study | N/A |
| *C. elegans*: CX19268 *prdx-2(gk169)* II*; kyEx7074* [*flp-15p::prdx2a cDNA::SL2::GFP + myo-3::mCherry*] | This study | N/A |
| *C. elegans*: CX19300 *prdx-2(gk169)* II*; kyEx7082* [*str-2p::prdx2a_C49S cDNA::SL2::GFP + myo-3::mCherry*] | This study | N/A |
| *C. elegans*: CX19301 *prdx-2(gk169)* II*; kyEx7083* [*str-2p::prdx2a_C49S cDNA::SL2::GFP + myo-3::mCherry*] | This study | N/A |
| *C. elegans*: CX19303 *prdx-2(gk169)* II*; kyEx7085* [*str-2p::prdx2a_C170S cDNA::SL2::GFP + myo-3::mCherry*] | This study | N/A |
| *C. elegans*: CX19304 *prdx-2(gk169)* II*; kyEx7086* [*str-2p::prdx2a_C170S cDNA::SL2::GFP + myo-3::mCherry*] | This study | N/A |
| *C. elegans*: FK103 *tax-4(ks28)* III | CGC | RRID:WB-STRAIN:WBStrain00007498 |
| *C. elegans*: CX19241 *prdx-2(gk169)* II*; kyIs722* [*str-2p::GCaMP5* (AWC<sup>ON</sup>) + *elt-2::mCherry*] (AWC<sup>ON</sup>) | This study | N/A |
| *C. elegans*: CX19349 *prdx-2(gk169)* II*; oyIs91* [*odr-1p(1kb)::GCaMP3* (AWC) *+ srsx-3::mScarlett* (AWC<sup>OFF</sup>) *+ unc-122::dsRed*] | This study | N/A |
| *C. elegans*: CX19339 *prdx-2(gk169)* II*; kyEx7115* [*str-2p::prdx2b cDNA::SL2::GFP* (AWC<sup>ON</sup>) *+ myo-3::mCherry*] | This study | N/A |
| *C. elegans*: CX19340 *prdx-2(gk169)* II*; kyEx7116* [*str-2p::prdx2b cDNA::SL2::GFP* (AWC<sup>ON</sup>) *+ myo-3::mCherry*] | This study | N/A |
| *C. elegans*: CX19342 *prdx-2(gk169)* II*; kyEx7118* [*str-2p::prdx2c cDNA::SL2::GFP* (AWC<sup>ON</sup>) *+ myo-3::mCherry*] | This study | N/A |
| *C. elegans*: CX19343 *prdx-2(gk169)* II*; kyEx7119* [*str-2p::prdx2c cDNA::SL2::GFP* (AWC<sup>ON</sup>) *+ myo-3::mCherry*] | This study | N/A |
| *C. elegans*: CX19376 *kyEx7131* [*prdx-2p1:: SL2::GFP + str-2p::mCherry*] | This study | N/A |
| *C. elegans*: CX19379 *kyEx7134* [*prdx-2p2:: SL2::GFP + str-2p::mCherry*] | This study | N/A |
| *C. elegans*: CX19382 *kyEx7137* [*prdx-2p3:: SL2::GFP + str-2p::mCherry*] | This study | N/A |
| *C. elegans*: CX19137 *tax-4(p678)* III; *kyEx3083* [*str-3p::tax-4::SL2::GFP +elt-2::GFP*]; *kyEx4233* [*ceh-36p::tax-4::SL2::GFP + myo-3p::mCherry*], *tax-4* rescue in ASI and AWC | This study | N/A |
| *C. elegans*: CX11757 *daf-1(m40)* IV; *kyEx3180* [*odr-3p::daf-1* (AWC) + *elt-2::mCherry*] | Bargmann lab stock | WB-STRAIN: CX11757 |
| *C. elegans*: JN1701 *ins-1(nr2091)* IV*; peEx1701* [*daf-7p::ins-1::Venus*] | Yuichi Lino lab | N/A |
| *C. elegans*: JN1702 *ins-1(nr2091)* IV*; peEx1702* [*ins-1p::ins-1::Venus*] | Yuichi Lino lab | N/A |
| *C. elegans*: FK181 *ksIs2* [*daf-7p::GFP + rol-6(su1006)*] | CGC | RRID:WB-STRAIN:WBStrain00007510 |
| *C. elegans*: CX19062 *ins-1(nr2091)* IV*; ksIs2* [*daf-7p::GFP + rol-6(su1006)*] | This study | N/A |
| *C. elegans*: PY12200 *ins-1(oy158)* IV | Piali Sengupta lab | N/A |
| *C. elegans*: PY12202 *ins-1(oy158)* IV; *oyEx661* [*ifb-2p::nCre::SL2::GFP + unc-122p::dsRed*] | Piali Sengupta lab | N/A |
| *C. elegans*: PY12203 *ins-1(oy158)* IV; *oyEx662* [*gcy-28dp::nCre::SL2::GFP + unc-122p::dsRed*] | Piali Sengupta lab | N/A |
| *C. elegans*: PY12204 *ins-1(oy158)* IV; *oyEx663* [*odr-2b(3a)p::nCre::SL2::GFP + unc-122p::dsRed*] | Piali Sengupta lab | N/A |
| *C. elegans*: CX1095 *daf-2(ky1087 ky1095)* III | Bargmann lab stock | WB-STRAIN: CX1095 |
| *C. elegans*: CX18084 *daf-2(ky1087 ky1095)* III; *kyEx6436* [*tax-4p::nFLP + elt-2p::nGFP*] | Bargmann lab stock | WB-STRAIN: CX18084 |
| *C. elegans*: CX18085 *daf-2(ky1087 ky1095)* III; *kyEx6437* [*odr-1p::nFLP* (AWC*) + elt-2p::nGFP*] | Bargmann lab stock | WB-STRAIN: CX18085 |
| *C. elegans*: CX18086 *daf-2(ky1087 ky1095)* III; *kyEx6438* [*str-2p::nFLP* (AWC<sup>ON</sup>) *+ elt-2p::nGFP*] | Bargmann lab stock | WB-STRAIN: CX18086 |
| *C. elegans*: CX18184 *daf-2(ky1087 ky1095)* III; *kyEx6492* [*str-3p::nFLP* ASI) *+ myo-2p::mCherry*] | Bargmann lab stock | WB-STRAIN: CX18184 |
| *C. elegans*: CX18185 *daf-2(ky1087 ky1095)* III; *kyEx6493* [*elt-2p::nFLP + myo-2p::mCherry*] | Bargmann lab stock | WB-STRAIN: CX18185 |
| *C. elegans*: CX19252 *ins-1(nr2091)* IV*; kyIs722* [*str-2p::GCaMP5* (AWC<sup>ON</sup>) *+ elt-2::mCherry*] | This study | N/A |
| *C. elegans*: CX19242 *daf-2c(pe2722)* III*; kyIs722* [*str-2p::GCaMP5* (AWC<sup>ON</sup>) *+ elt-2::mCherry*] | This study | N/A |
| *C. elegans*: *Is*[*ceh-36p::mCasp1*], AWC ablation | Kazushi Yoshida | N/A |
| *C. elegans*: CX19389 *lite-1(ce314) gur-3(ok2245)* X; *kyEx4467* [*str-2p::GCaMP5* (AWC<sup>ON</sup>) *+ elt-2::mCherry*] | This study | N/A |
| *C. elegans*: VC1151 *prdx-3(gk529)* III | CGC | RRID:WB-STRAIN:WBStrain00036368 |
| *C. elegans*: TQ10521 *gsr-1(xu414)* III | CGC | WB-STRAIN: TQ10521 |
| *C. elegans*: VZ1 *trx-1(ok1449)* II | CGC | RRID:WB-STRAIN:WBStrain00040309 |
| *C. elegans*: VZ13 *trx-2(tm2720)* V | CGC | RRID:WB-STRAIN:WBStrain00040311 |
| *C. elegans*: VZ14 *trxr-2(tm2047)* III *trxr-1(sv47)* IV | CGC | RRID:WB-STRAIN:WBStrain00040312 |
| *C. elegans*: CX19385 *daf-2c(pe2722)* III*; ksIs2* [*daf-7p::GFP + rol-6(su1006)*] | This study | N/A |
| *C. elegans*: CX19216 *daf-1(m40)* IV*; kyIs722* [*str-2p::GCaMP5* (AWC<sup>ON</sup>)*+ elt-2::mCherry*] | This study | N/A |
| *C. elegans*: CX19390 *prdx-2(gk169)* II*; kyEx7140* [*str-2p::prdx2a cDNA::SL2::mCherry* (AWC<sup>ON</sup>) *+ myo-3::mCherry*];<br>*kyIs722* [*str-2p::GCaMP5* (AWC<sup>ON</sup>) *+ elt-2::mCherry*] | This study | N/A |
| *C. elegans*: CX19285 *prdx-3(gk529)* III; *kyEx7076* [*str-2p::prdx3 cDNA::SL2::GFP* (AWC<sup>ON</sup>) *+ myo-3::mCherry*] | This study | N/A |
| Software and algorithms |  |  |
| MATLAB (2024b) | MathWorks | https://www.mathworks.com/products/matlab.html |
| Fiji (ImageJ2) (v1.54f) | National Institute of Health | https://imagej.nih.gov/ij/ |
| Streampix (V7.0.20) | Norpix | https://www.norpix.com/products/streampix/streampix.php |
| Adobe Illustrator 2026 | Adobe | https://www.adobe.com/creativecloud.html |
| Prism 10 (v10.2.3) | GraphPad | http://www.graphpad.com |
| ChemDraw (v 20.1) | Revvity Signals | http://www.revvitysignals.com |
| Micro-Manager (v 2.0.0-beta3) | MMStudio | http://www.micro-manager.org |
| Other |  |  |
| PL-D7715 Camera | PixelLink | Cat#PL-D7715 |
| Andor iXon EMCCD Camera | Andor | Cat# DU-897 |

### RESOURCE AVAILABILITY

#### Lead contact

All information and requests should be directed to the lead contact, Cori Bargmann.

#### Materials availability

All *C. elegans* reagents and strains used in this study are available upon request from the lead contact following completion of a materials transfer agreement if required. Requests for *Pseudomonas aeruginosa* strains should be directed to Lars Dietrich.

### EXPERIMENTAL MODEL AND SUBJECT DETAILS

#### C. elegans strains

*C. elegans* strains were maintained on nematode growth medium (NGM) agar plates seeded with bacterial diet *E. coli* BW25113 at 20°C, unless noted. Strains were either provided by the Caenorhabditis Genetics Center (CGC), the Bargmann strain collection, other laboratories, or generated in this study, as described in the Key Resource Table and Table S1. Genotypes of strains with GPCR mutations^30^ are provided in Table S1.

#### Bacterial strains

*E. coli* BW25113 and its derivatives Δ*crp* and Δ*cysE* were cultured in Lysogeny Broth (LB) liquid medium at 37°C. All *P. aeruginosa* PA14 strains were streaked from frozen stocks onto LB plates and grown at 37°C for 20 hours. Plates were stored at 4°C and used within one week.

### METHOD DETAILS

#### Molecular biology and generation of transgenes

Three promoter fragments from the *prdx-2* gene (422 bp upstream of *prdx-2a*, 245 bp upstream of *prdx-2c,* or 1256 bp upstream of *prdx-2b*) were amplified from *C. elegans* genomic DNA and inserted into the *pSM::SL2::GFP::short unc-54 3’ UTR* vector, which has minimal intestinal expression. Injection mixtures with *prdx-2* promoter::GFP plasmids at 50 ng/μL and the co-injection marker *Pstr-2::mCherry* (50 ng/μL) were separately injected into *C. elegans* wild type PD1074. Three independent transgenic lines with similar expression patterns were segregated for each promoter::GFP fusion.

To construct plasmids for *prdx-2* rescue in *C. elegans* neurons, cDNAs of *prdx-2* isoform a (588 bp), *prdx-2* isoform b (600 bp), or *prdx-2* isoform c (606 bp) were amplified from a *C. elegans* cDNA library and inserted into the *pSM::SL2::GFP::short unc-54 3’ UTR* vector along with desired promoters (*flp-15p*, 2402 bp or *str-2p*, 2074 bp). Injection mixtures with *prdx-2* rescue plasmids at 30 ng/μL and the co-injection marker *Pmyo-3::mCherry* 3 ng/μL were separately injected into VC289 *prdx-2(gk169)* II. At least two independent transgenic lines for each plasmid were assayed for behavioral rescue.

Plasmids bearing *prdx-2a* mutations in the catalytic sites Cysteine 49 and 170 were generated using the standard site-directed mutagenesis protocols from New England Biolabs, using *str-2p::prdx-2a cDNA::SL2::GFP::short unc-54 3’ UTR* plasmids as the templates. Procedures used for microinjection and isolation of transgenic lines were as described.

#### Pathogen avoidance assay

Lawn avoidance assays were performed on NGM agar prepared by mixing sodium chloride (3 g), peptone (2.5 g), Bacto agar (22 g) and 1 mL 5 mg/mL cholesterol stock in 1 L Mili Q water. After sterilization, 1 mM CaCl_2_, 1 mM MgSO_4_ and 25 mM potassium phosphate at pH 6.0 were added and 6 mL of agar was dispensed into individual wells of six-well plates (Corning Costar, Cat#3516). Agar plates were left on a benchtop without stacking for two days before being collected into a container at room temperature and used within one week.

Single colonies of PA14 WT or mutant strains were picked into 2.5 mL of LB liquid cultures and grown at 25°C for 20 hours, with agitation at 250 rpm. A well-grown PA14 liquid culture was defined by an endpoint OD_600_ at 4-5, and a green/blue color except for PA14 mutants with no pyocyanin production. 10 μL of PA14 liquid cultures were completely mixed and seeded into the center of individual wells of six-well plates, which were dried in a laminar flowing hood for 20 minutes. After the liquid was fully absorbed (usually 10-15 minutes depending on humidity), all plates were incubated at 25°C for 24 hours. Only PA14 lawns without thin peripheral bacterial growth outside the boundary (“halos”) were used for behavioral assessment.

Approximately 15 L4 animals of the desired genotypes were transferred onto each well of six-well plates seeded with indicated bacterial genotypes. Each six-well plate was illuminated by a backlight (Metaphase Lighting Technologies) with a low pass filter and video-recorded for 20 hours at 21°C in behavioral rigs equipped with 15 MP cameras (Pixelink). The recording rate was one frame per minute. Videos were cropped and individual wells were analyzed using published MatLab code (https://doi.org/10.5281/zenodo.10723701).^11^

Avoidance behavior on *E. coli* strains was analyzed in a similar protocol as described.^10^

#### Phenazine determination

To determine levels of phenazines, PA14 WT or mutants were grown on agar plates as described above (pathogen avoidance assay). The agar in each well of the six-well plates, including the bacterial lawn, was cut and chopped into squares (∼ 6 mL total volume). Agar slices were placed into 15 mL falcon tubes with 6 mL of methanol and rotated gently in the dark at room temperature for 16 hours. The resulting extract was filtered using Corning Costar Spin-X centrifuge tube filters (Millipore Sigma cat#CLS8160), transferred to a glass vial (5 mL), dried using a Speed Vac Concentrator, resuspended in 500 μL of 50% methanol in water and centrifuged at 13,000 rpm for 1 min to remove debris. A 50 μL sample of the resulting supernatant was loaded onto an Agilent 1100 HPLC system equipped with a Kinetex Biphenyl reverse phase column (Phenomenex 00F-4622-E0) and analyzed using a defined gradient.^32^ Phenazines were identified based on absorption peak at 366 nm and quantified relative to commercial standards of PYO, PCA, PCN and 1-HP at known concentrations. The normalized concentrations reported in Figure 1 represent the average inferred concentration in the agar, although the actual phenazine distribution is likely to be highest near the lawn.

#### Survival assay

Bacteria were tested for toxicity as lawns in the “slow killing” configuration, 100 μL of PA14 WT, Δ*phz, ΔphzM* or BigBlue liquid culture was spread onto a 6 cm plate with 10 mL NGM agar to generate a small lawn, then incubated at 25°C for 24 hours. Approximately 20 L4 animals were picked onto each assay plate and incubated at 25°C. Survival was evaluated by responses after gentle prodding. Animals that were lost or crawled off the agar were censored. At least three independent assays were conducted per condition.

#### ***daf****-7::gfp* reporter assay

L4 animals carrying *Pdaf-7::gfp* were picked onto behavioral assay plates seeded with *E. coli* (BW25113), PA14_WT, or PA14 phenazine mutants and incubated at 21°C for 16 hours. To test the effects of chemicals in *daf-7* induction, 25 μL of phenazines at defined concentrations was added onto desired bacteria and allowed to dry before assays. DMSO was used as the solvent to dissolve commercial chemicals and as the control condition. Animals mounted onto 4% agarose pads with 20 mM sodium azide for paralysis were then imaged under the same parameters (40x objective with oil, Z-stack and exposure time for GFP channel) on the Zeiss Axioimager Z1 across all conditions. Quantification of GFP fluorescence intensity was performed using maximum fluorescence intensity projections of ASI and ASJ neurons in FIJI (Image J2).

#### Chemical supplementation for behavior

Phenazines including pyocyanin, PCA, PCN, 1-HP, or phenazine methosulfate (PMS) (Cayman Chemical) were individually dissolved in DMSO to obtain 5 mg/mL stocks. To test the effects of chemicals on behavior, 5 μg of individual phenazines was applied to the indicated PA14 mutant strains one hour before the behavioral assay, and lawn avoidance was examined as described above.

#### Calcium imaging and data processing

Calcium imaging was performed using previously described microfluidic devices.^91^ Stimuli including odors or chemicals were dissolved in S. basal (100 mM NaCl, 50 mM KPO_4_ at pH 6.0, the control buffer) to reach the desired concentrations, which were chosen based on the phenazine measurements described above. A short period of sonication was sometimes required to completely dissolve phenazines (DMSO was avoided because it suppresses AWC neuronal activity at 0.1% v/v). Animals at the L4 stage were treated on *E. coli*, PA14 or other bacterial food for 14-16 hours before removal and transfer into S. basal buffer with 1 mM tetramisole (anesthetic). They were then individually loaded into a microfluidic chip for imaging at 21°C using an Axiovert 100TV widefield epifluorescence microscope equipped with a 63x 1.4 NA Zeiss APOCHRMAT objective mounted on an Andor iXon+ DU-897 EMCCD camera. A CHROMA 49904-ET Laser Bandpass filter set was used to produce narrow bandwidth blue light illumination (484-492 nm). All videos were acquired at an exposure time of 200 ms (5 fps), with light intensity at 15% for AWC^ON^::GCaMP5 and 50% for AWC^OFF^::GCaMP3. Stimuli were delivered using a valve bank with a program of 40 s buffer/30 s chemical trigger/40 s buffer for three times; the three stimuli were averaged in the following analysis. For imaging AWC^ON^ responses, both PA14-exposed animals and control animals grown on *E. coli* were tested in each imaging session, a precaution to exclude the effects of shear stress on AWC calcium levels.^92,93^ Interspersed genotypes of either *C. elegans* or bacteria were assayed on the same imaging day. We observed consistent suppression of AWC^OFF^ calcium responses by pyocyanin across all conditions, suggesting that shear stress, which activates both AWC^ON^ and AWC^OFF^ neurons, did not affect the results.^92,93^ Image stacks were recorded followed by motion correction. The region of interest (ROI) was manually defined around the cell body and background fluorescence intensity was subtracted to obtain raw fluorescence intensity. F_0_ was set to averaged fluorescence intensity for 10 s before trigger onset. ΔF indicated amplitude change (F-F_0_), and peak ΔF/F_0_ represent maximum amplitude change of chemical response for average of 10 s. For each genotype and condition at least two independent imaging sessions were conducted over at least two different days. All chemical solutions were freshly prepared on the day of imaging.

### QUANTIFICATION AND STATISTICAL ANALYSIS

#### Statistical analysis

Statistical analyses were performed using GraphPad Prism v10 and are indicated in the figure legends and Table S2.

## ACKNOWLEDGEMENTS

We thank Javier Apfeld, Piali Sengupta, Yoav Printz, Caroline Erickson, and other members of the Bargmann lab for their comments on the manuscript. We thank Kentaro Noma, Yuichi Lino, Changchun Chen, Kazushi Yoshida, Piali Sengupta, NBRP, and the Caenorhabditis Genetics Center (P40 OD010440) for sharing strains. We thank Piali Sengupta and Jihye Yeon for providing technical suggestions and troubleshooting AWC calcium imaging, and Sean Brady for sharing equipment. *Pseudomonas aeruginosa* PA14 was a gift from J. N. Engel. L.F. was supported by a postdoctoral fellowship from the Kavli Institute for Neural Systems. L.E.P.D. was supported by the NIH (R01AI103369). C.I.B. was supported by a grant from the Chan Zuckerberg Initiative.

## AUTHOR CONTRIBUTIONS

L.F. and C.I.B. designed experiments. L.F. conducted behavioral, genetic, molecular and imaging experiments. M.K.S., L. F., and L.E.P.D. measured phenazine concentrations. J. T. conducted behavioral experiments and generated transgenic strains. S. O. and J. M-S. performed behavioral experiments. L.F. and C.I.B. analyzed and interpreted results and wrote the paper with input from all authors.

## INCLUSION AND DIVERSITY

We support diverse, inclusive, and equitable conduct of research.

## Supplemental Figures and Videos

**Figure S1.**
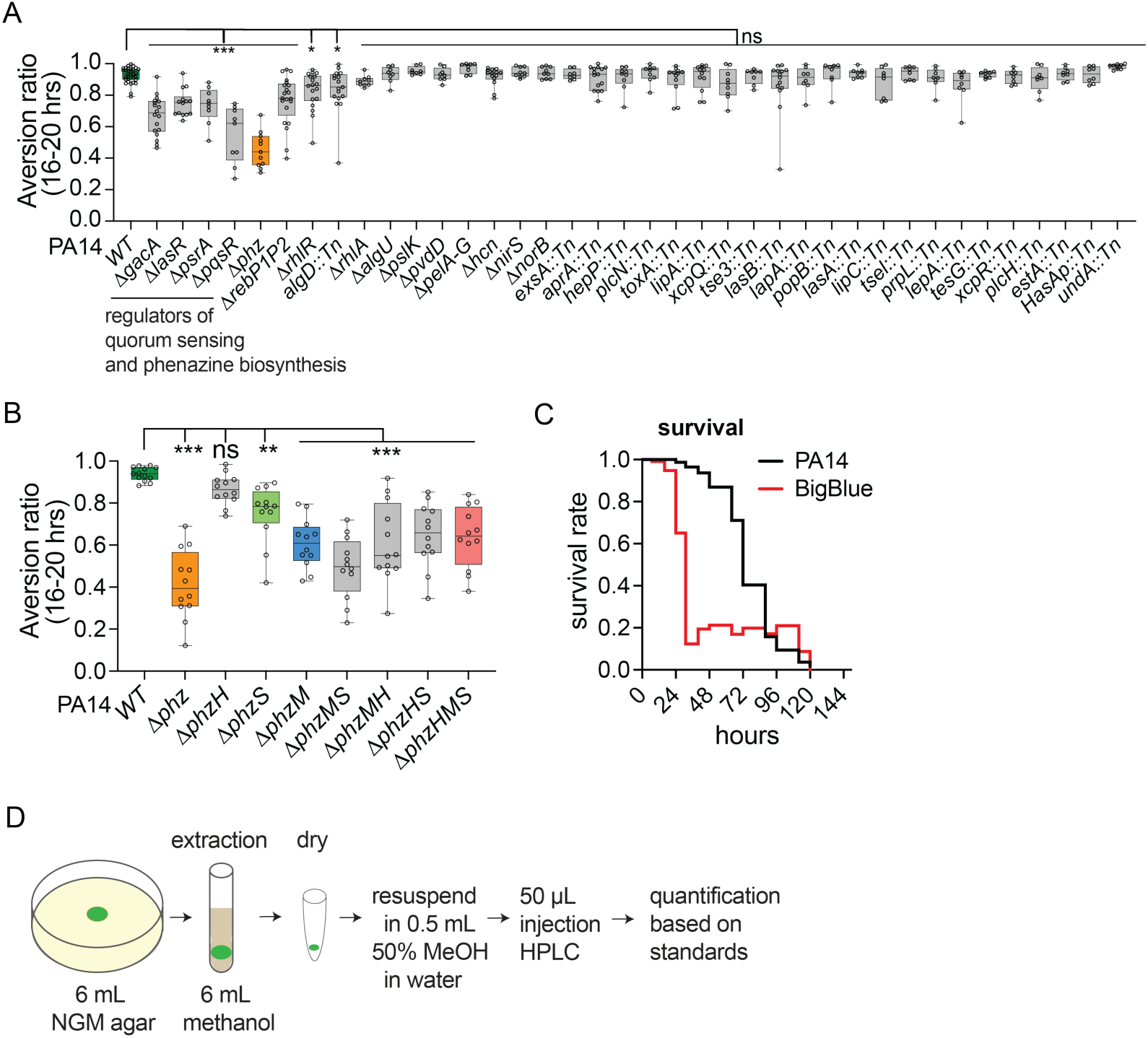
PA14 mutant screen and biochemical analysis. (A) PA14 mutants screened in the lawn avoidance assay (n=8-33 across conditions). (B) Lawn avoidance of phenazine biosynthesis mutants (WT, n=13; mutants, n=12). For A and B, each data point represents the average aversion ratio across 16-20 hours in a single assay. Results are shown with median ± quartiles in boxes and Min to Max whiskers. ns, not significant, *P<0.05, **P<0.01, ***P<0.001 by one-way ANOVA corrected by Dunnett’s multiple comparisons test. (C) Wild type animals show shorter survival rate on the BigBlue mutant, which has an increased copy number of Δ*phzM*. (D) Workflow for phenazine extraction under growth conditions of the behavioral assay.

**Figure S2.**
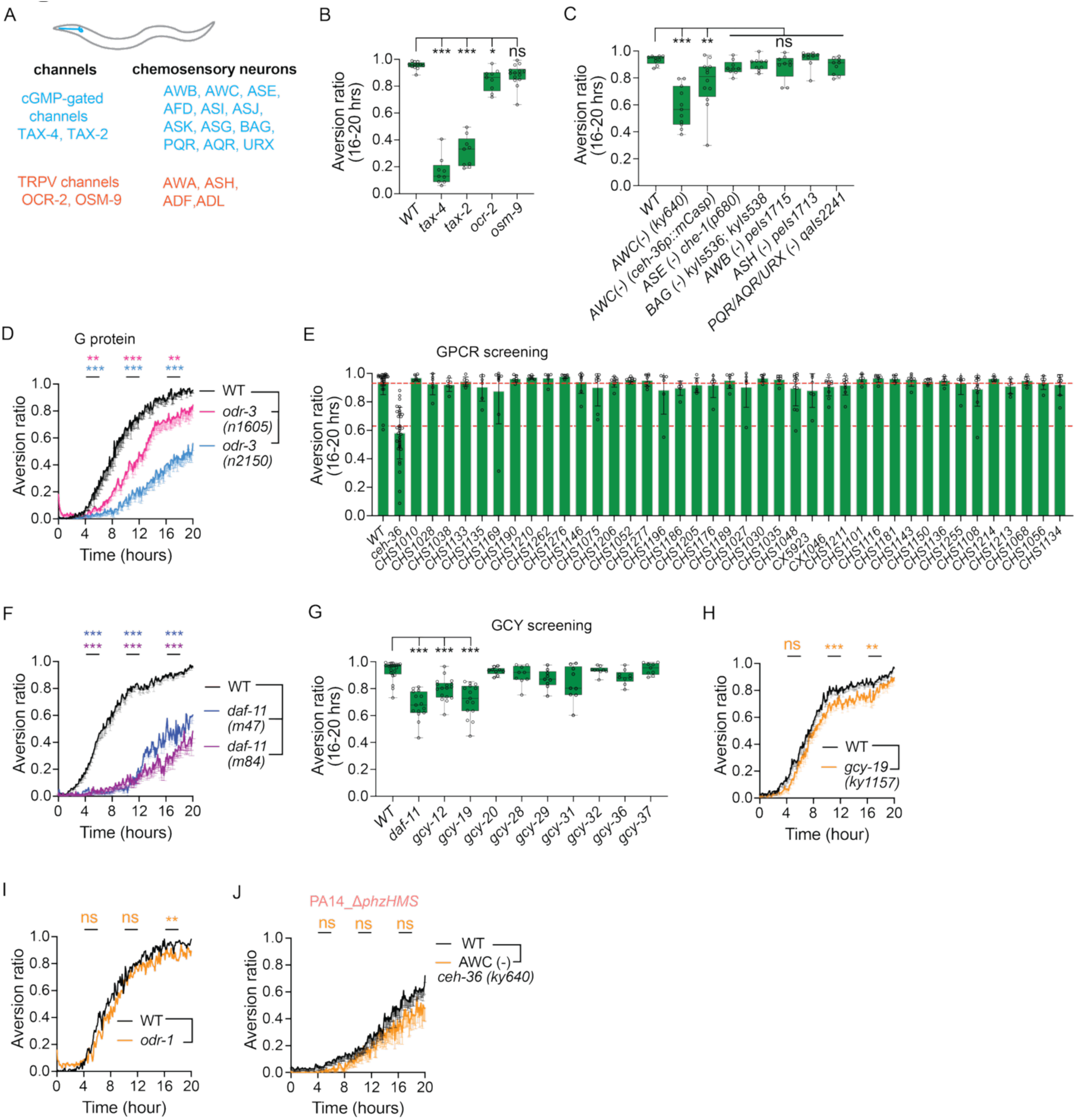
Identification of the chemosensory AWC neurons required for pathogen avoidance. (A) *C. elegans* chemosensory signal transduction uses two families of channels that are expressed in different chemosensory neurons. (B) Behavioral responses of *C. elegans* chemosensory channel mutants (n=9-14 across conditions). Related to Figure 2A. (C) Among tested caspase-mediated ablations and cell fate mutants affecting chemosensory neurons, only AWC was associated with defective PA14 lawn avoidance. Related to Figure 2D. For B and C, each data point represents the average aversion ratio across 16-20 hour in a single assay (n=9-12 across conditions). Results are shown with median ± quartiles in boxes and Min to Max whiskers. ns, not significant, *P<0.05, **P<0.01, ***P<0.001 by one-way ANOVA corrected by Dunnett’s multiple comparisons test. (D) Two independent mutations in the *odr-3* G protein caused significant defects in PA14 lawn avoidance. n=12 assays for WT and mutants. **P<0.01, ***P<0.001 by one-way ANOVA corrected by Dunnett’s multiple comparisons test. (E) Behavioral responses of AWC-expressed GPCR mutants. Each strain has mutations in 1-4 predicted G protein-coupled chemoreceptor genes that are expressed in AWC neurons (57 genes in total);^30,49^ genotypes are provided in Table S2. The AWC cell fate mutant *ceh-36* is included for comparison. At least 6 assays were conducted for each strain. (F) Two independent mutations in the *daf-11* receptor guanylate cyclase caused significant defects in PA14 lawn avoidance. WT, n=21; *daf-11*(*m47*), n=9; *daf-11*(*m84*), n=12. ***P<0.001 by one-way ANOVA corrected by Dunnett’s multiple comparisons test. (G) Mutations in three genes encoding receptor guanylate cyclases expressed in AWC caused significant defects in PA14 lawn avoidance: *daf-11, gcy-12* and *gcy-19*. Each data point indicates an individual assay (at least 9 assays tested for each genotype). Results are shown with median ± quartiles in boxes and Min to Max whiskers. ***P<0.001 by one-way ANOVA corrected by Dunnett’s multiple comparisons test. (H) A second *gcy-19* mutant generated by CRISPR-Cas9 mutagenesis had weak defects in PA14 lawn avoidance. n=15 assays for both WT and *gcy-19* mutant. ns, not significant, **P<0.01, ***P<0.001 by two-tailed unpaired t test. (I) A mutation in the *odr-1* receptor guanylate cyclase that affects chemotaxis to many volatile odors did not affect PA14 lawn avoidance. WT, n=9; *odr-1*, n=11. ns, not significant by two-tailed unpaired t test. (J) Comparable avoidance of Δ*phzHMS* lawns by wild-type *C. elegans* (n=9) and the AWC cell fate mutant *ceh-36* (n=6). n≥6 assays, ns, not significant by two-tailed unpaired t test.

**Figure S3.**
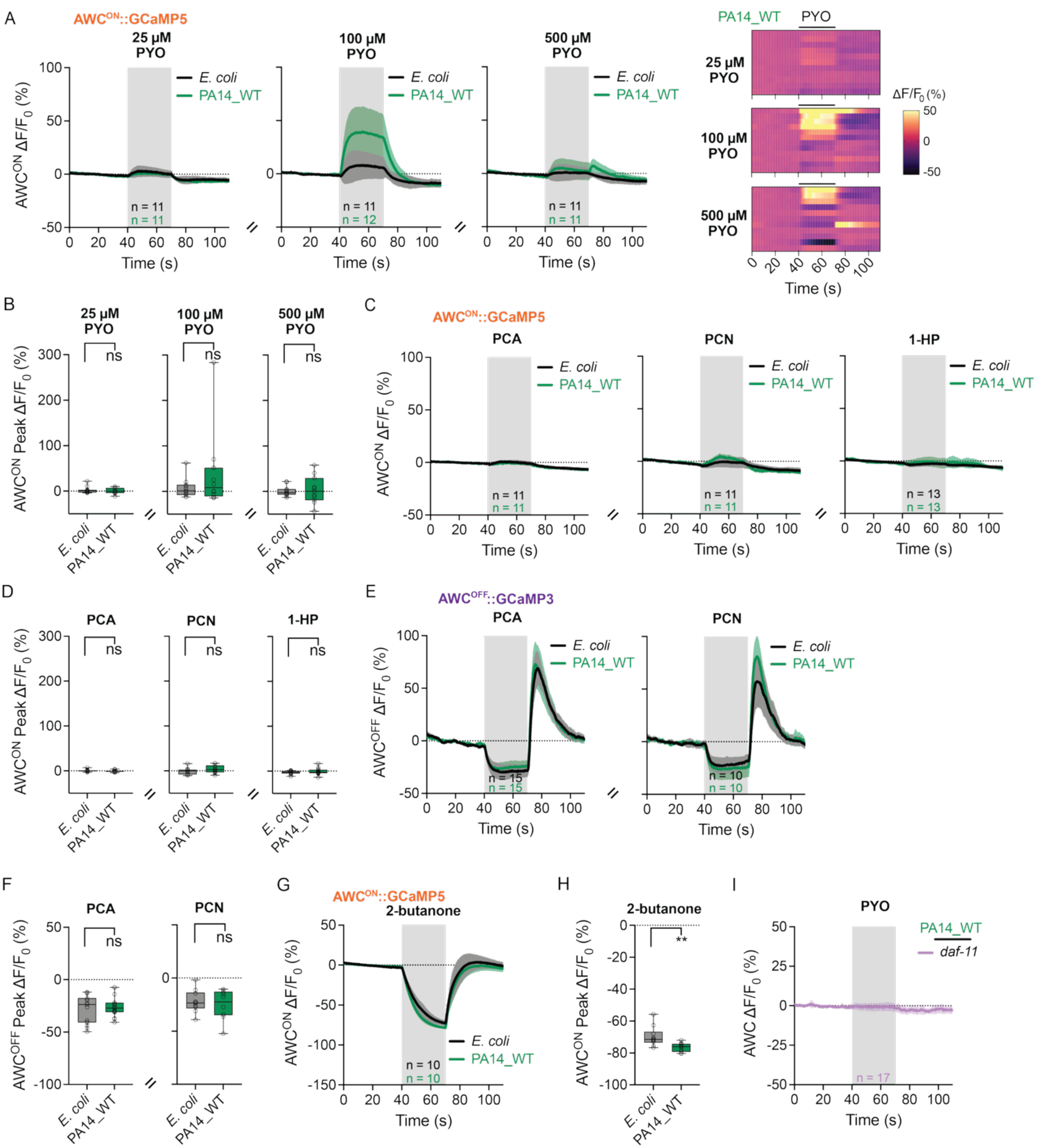
AWC calcium responses to different sets of phenazines or odors. (A) AWC^ON^ calcium responses to 25 µM, 100 µM or 500 µM pyocyanin in animals exposed to PA14 or control *E. coli* for 14-16 hours. Left panels, average responses; right panels, heat map of responses in animals exposed to PA14. Each row indicates the response from an individual animal. (B) Quantification of peak changes in fluorescence intensity from (A). (C) AWC^ON^ calcium was not increased by PCA (200 µM), PCN (200 µM) or 1-HP (100 µM) regardless of food experience. (D) Quantification of peak changes in fluorescence intensity from (C). (E) AWC^OFF^ calcium was reduced by PCA (200 µM) or PCN (200 µM) regardless of food experience. (F) Quantification of peak changes in fluorescence intensity from (E). (G) AWC^ON^ calcium was reduced by 2-butanone (10^7 dilution, ∼ 1.1 µM) regardless of food experience. (H) Quantification of peak changes in fluorescence intensity from (G). (I) *daf-11(m47)* mutants showed no response to pyocyanin after pathogen exposure. *daf-11* affects gene expression of marker genes in AWC neurons, and as a result it is not possible to distinguish between AWC^ON^ and AWC^OFF^ neurons in this strain. For GCaMP traces (A, C, E, G, I), light grey shading indicates the 30 s stimulus pulse, lines represent mean response, and shaded area indicates SEM. In bar graphs (B, D, F, H), each data point represents an individual animal, and figures show median, first and third quantile, and Min to Max whiskers. ns, not significant, **P<0.01. P values were derived from two-tailed Mann-Whitney test.

**Figure S4.**
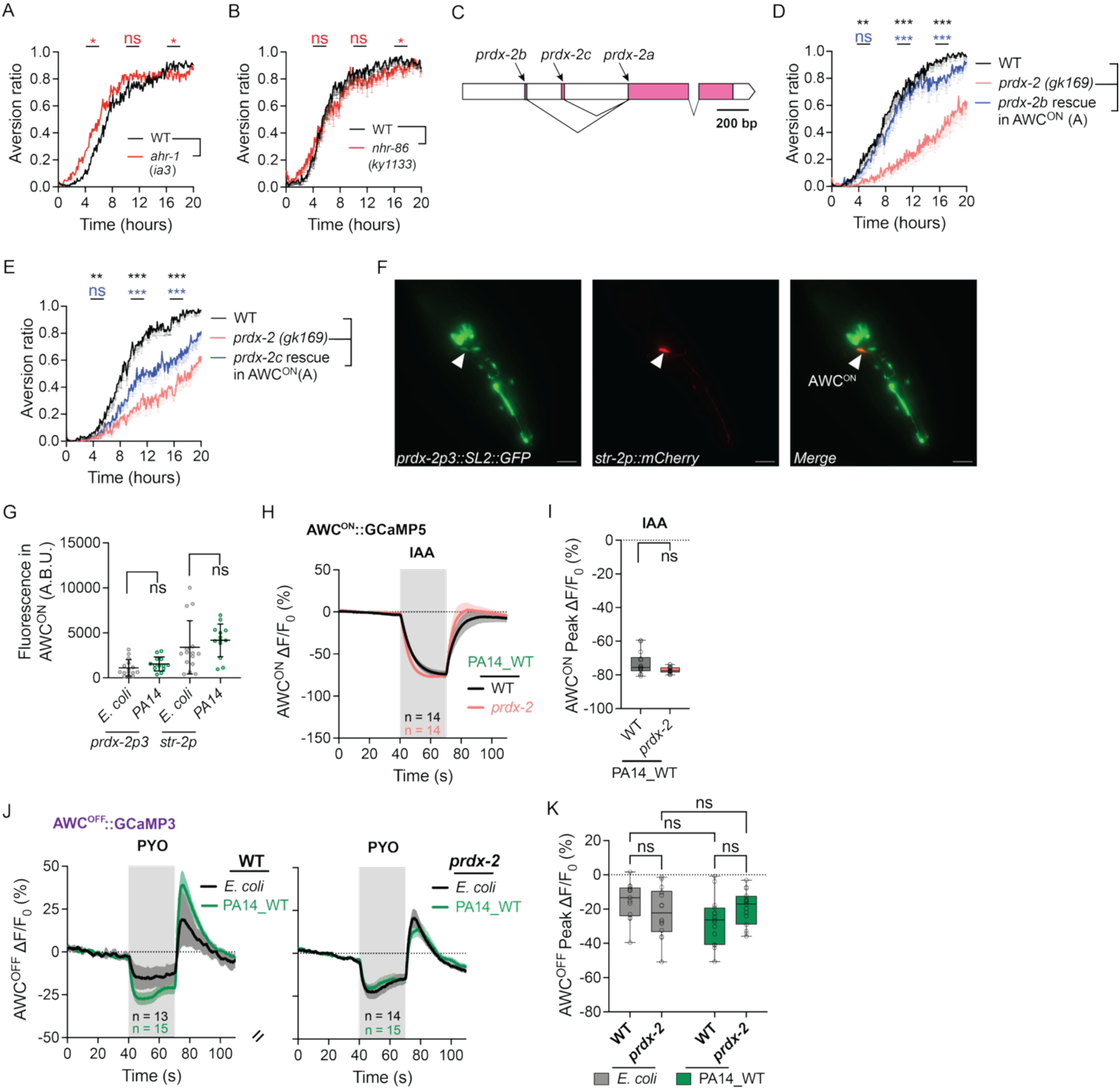
*prdx-2* is required in AWC^ON^ neurons for pathogen avoidance. (A) *ahr-1* is not required for lawn avoidance (n=11 for WT and *ahr-1*). The mammalian aryl hydrocarbon receptor AHR senses bacterial pigments including PYO and 1-HP to regulate antibacterial defense.^56^ (B) *nhr-86* is not required for lawn avoidance (n=9 for WT and *nhr-86*). The nuclear hormone receptor NHR-86 in *C. elegans* binds PCN to trigger immune response.^19^ For A and B, traces are shown as mean of all replicates and SEM and quantified as described above. ns, not significant, *P<0.05 by two-tailed unpaired t test. (C) In *C. elegans*, PRDX-2 has three isoforms and displays isoform-specific roles, for example, intestinal PRDX-2b protects animals from oxidative stress by neutralizing hydrogen peroxide.^79^ *prdx-2* is broadly expressed in *C. elegans*,^49^ including AWC^ON^ neurons, see below. (D) Expression of *prdx-2b* in AWC^ON^ neurons largely restored PA14 avoidance (n=9 across conditions). (E) Expression of *prdx-2c* in AWC^ON^ neurons partially restored PA14 avoidance (n=10 across conditions). For D-E, traces were shown as mean of all replicates and SEM. ns, not significant, **P<0.01, ***P<0.001 by one-way ANOVA corrected by Dunnett’s multiple comparisons test. (F) A 1.3 kb promoter fragment upstream of all *prdx-2* isoforms drove expression of GFP in AWC^ON^ neurons identified by expression of *str-2::mCherry*. Scale bars, 20 μm. (G) Pathogen exposure did not change expression of *prdx-2* and *str-2* reporter genes in AWC^ON^ neurons. Each dot indicates fluorescence intensity in an individual animal imaged in both GFP and mCherry channels. Animals on *E. coli*, n=15; animals on PA14, n=13. ns, not significant by two-tailed unpaired t test. (H) Loss of *prdx-2* did not change AWC^ON^ calcium responses to isoamyl alcohol (10^5 dilution) regardless of food experience. (I) Quantification of peak changes in fluorescence intensity from (H). (J) AWC^OFF^ calcium responses to pyocyanin (200 µM) in wild-type and *prdx-2* mutants in control conditions (*E. coli)* or after PA14 exposure. (K) Quantification of peak changes in fluorescence intensity in (J). For GCaMP traces (H, J), light grey shading indicates the 30 s stimulus pulse, lines represent mean response, and shaded area indicates SEM. In bar graph (I, K), each data point represents an individual animal, and figures show median, first and third quantile, and Min to Max whiskers. ns, not significant. P values were derived from two-tailed Mann-Whitney test (I) or two-way ANOVA with Tukey’s multiple comparisons test (K).

**Figure S5.**
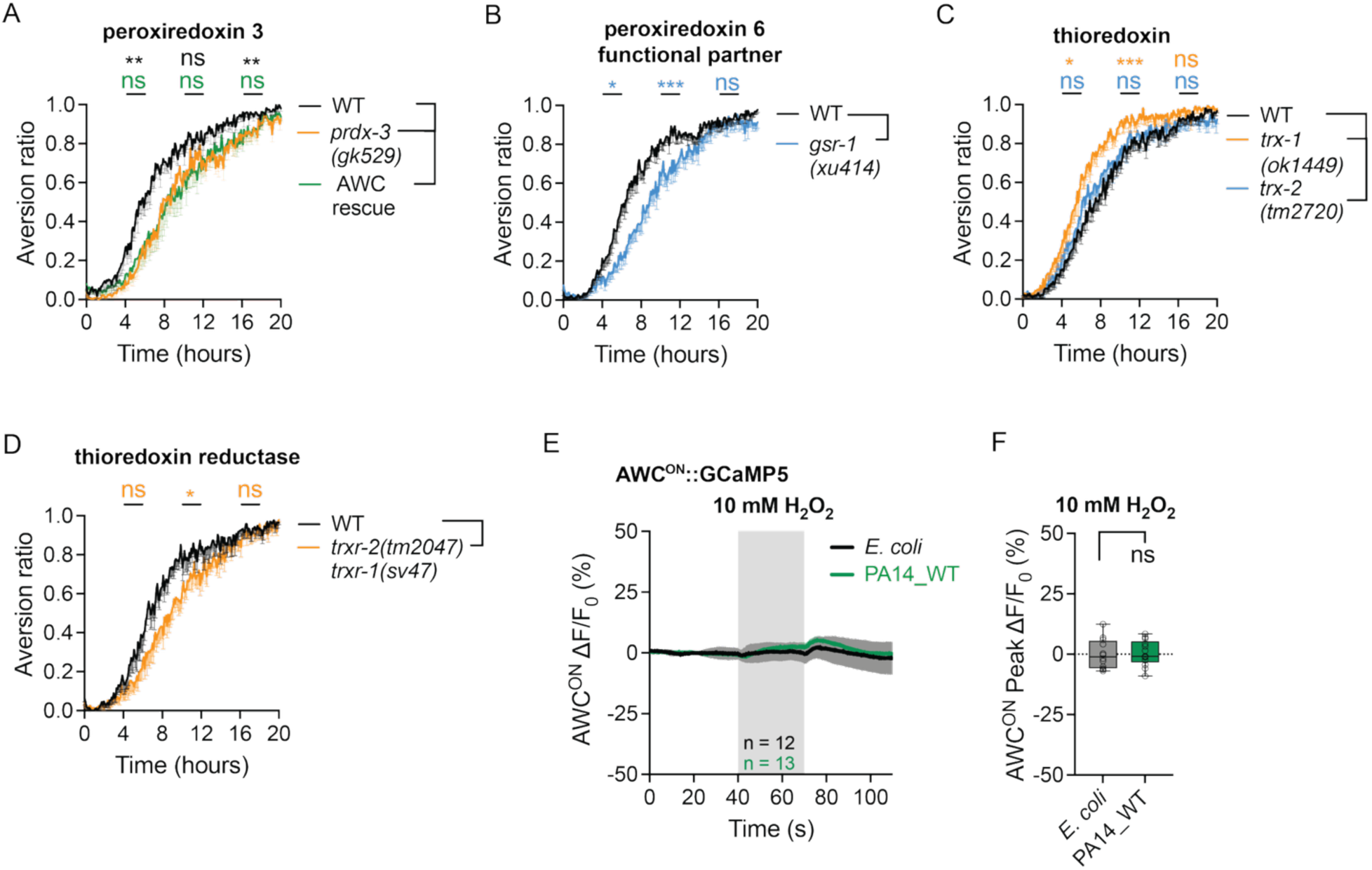
Lawn avoidance and the AWC^ON^ calcium response are genetically different from light and hydrogen peroxide responses. (A) Loss of the peroxiredoxin 3 (*prdx-3*) caused subtle changes in lawn avoidance, which were not modified by expression of a *prdx-3* cDNA in AWC^ON^ neurons (n=9 across conditions). (B) The *prdx-6* functional partner glutathione reductase (*gsr-1*) is not required for lawn avoidance (WT, n=13; *gsr-1*, n=10). (C) The thioredoxins, *trx-1* or *trx-2* are not required for lawn avoidance (WT, n=12; n=9 for both mutants). (D) A thioredoxin reductase *trxr-1 trxr-2* double mutant is not defective in lawn avoidance (n=9 for WT and mutant). For A-D, traces were shown as mean of all replicates and SEM and quantifications were performed as described above. ns, not significant, *P<0.05, **P<0.01, ***P<0.001 by two-tailed unpaired t test (B, D) or one-way ANOVA corrected by Dunnett’s multiple comparisons test (A, C). (E) AWC^ON^ calcium is not induced by 10 mM H_2_O_2_ regardless of food experience. Light grey shading indicates the 30 s stimulus pulse, lines represent mean response, and shaded area indicates SEM. (F) Quantification of peak changes in fluorescence intensity from (E). Each data point represents an individual animal, and figures show median, first and third quantile, and Min to Max whiskers. ns, not significant. P values were derived from two-tailed Mann-Whitney test.

**Figure S6.**
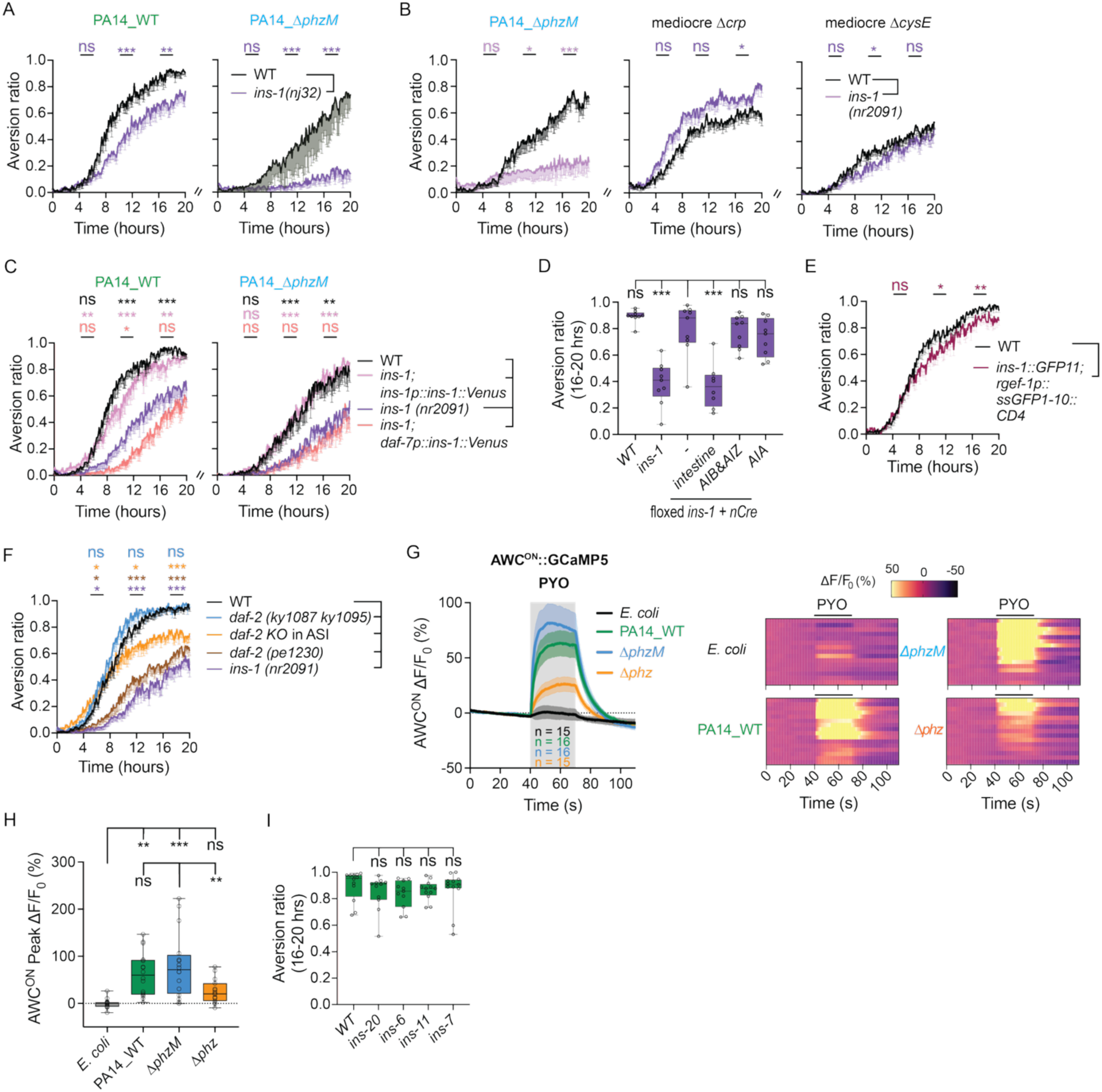
INS-1 signaling mediates PA14 lawn avoidance. (A) *ins-1(nj32)* mutants had reduced lawn avoidance on both PA14 and Δ*phzM* strains (n=8-9 across conditions). Related to Figure 5A. (B) *ins-1(nr2091)* mutants had reduced lawn avoidance on PA14 Δ*phzM* strains but normal avoidance of the mediocre *E. coli* mutants *Δcrp* and *ΔcysE* (n=8-12 across conditions). Related to Figure 5A. (C) *ins-1* rescue under its own promoter fully restored lawn avoidance on PA14 or *ΔphzM* strains (n=8-9 across conditions). (D) Deletion of *ins-1* in the intestine but not in neuronal cells resulted in defective PA14 lawn avoidance. Related to Figure 5B. Each data point represents the average aversion ratio across 16-20 hours in a single assay (n=8-9 across genotypes). Results are shown with median ± quartiles in boxes and Min to Max whiskers. ns, not significant, ***P<0.001 by one-way ANOVA corrected by Dunnett’s multiple comparisons test. (E) *ins-1* labeled with split GFP11 at its endogenous locus had normal PA14 lawn avoidance (WT, n=10; split GFP11-labeled *ins-1*, n=8). (F) Intermediate lawn avoidance upon *daf-2* cell-specific deletion in ASI neurons (n=8-15 across genotypes). Related to Figure 5E. For A-C and E-F, behavioral traces were shown as mean of all replicates and SEM and quantifications were performed as described above. ns, not significant, *P<0.05, **P<0.01, ***P<0.001 by two-tailed unpaired t-test (A, B, E) or one-way ANOVA corrected by Dunnett’s multiple comparisons test (C, F). (G) AWC^ON^ calcium responses to pyocyanin in controls *(E. coli*) or after exposure to PA14 or phenazine biosynthesis mutants for 14-16 hours. Compared to PA14, the Δ*phz* strain was less effective at sensitizing AWC^ON^ responses, but the Δ*phzM* strain resembled PA14, matching the effects of these strains on behavioral sensitization (Figure 1G). Left panel, average responses; right panels, heat map of all responses. In GCaMP traces, light grey shading indicates the 30 s stimulus pulse, lines represent mean response, and shaded area indicates SEM. In heatmaps, each row indicates the response from an individual animal. (H) Quantification of peak changes in fluorescence intensity from (G). Each data point represents an individual animal, and figures show median, first and third quantile, and Min to Max whiskers. ns, not significant, **P<0.01, ***P<0.001. P values were derived from one-way ANOVA with Tukey’s multiple comparisons test. (I) Other pathogen-related insulin genes are not required for PA14 lawn avoidance. Each data point represents the average aversion ratio across 16-20 hours in a single assay (n=11-12 across genotypes). Results are shown with median ± quartiles in boxes and Min to Max whiskers. ns, not significant, by one-way ANOVA corrected by Dunnett’s multiple comparisons test.

**Figure S7.**
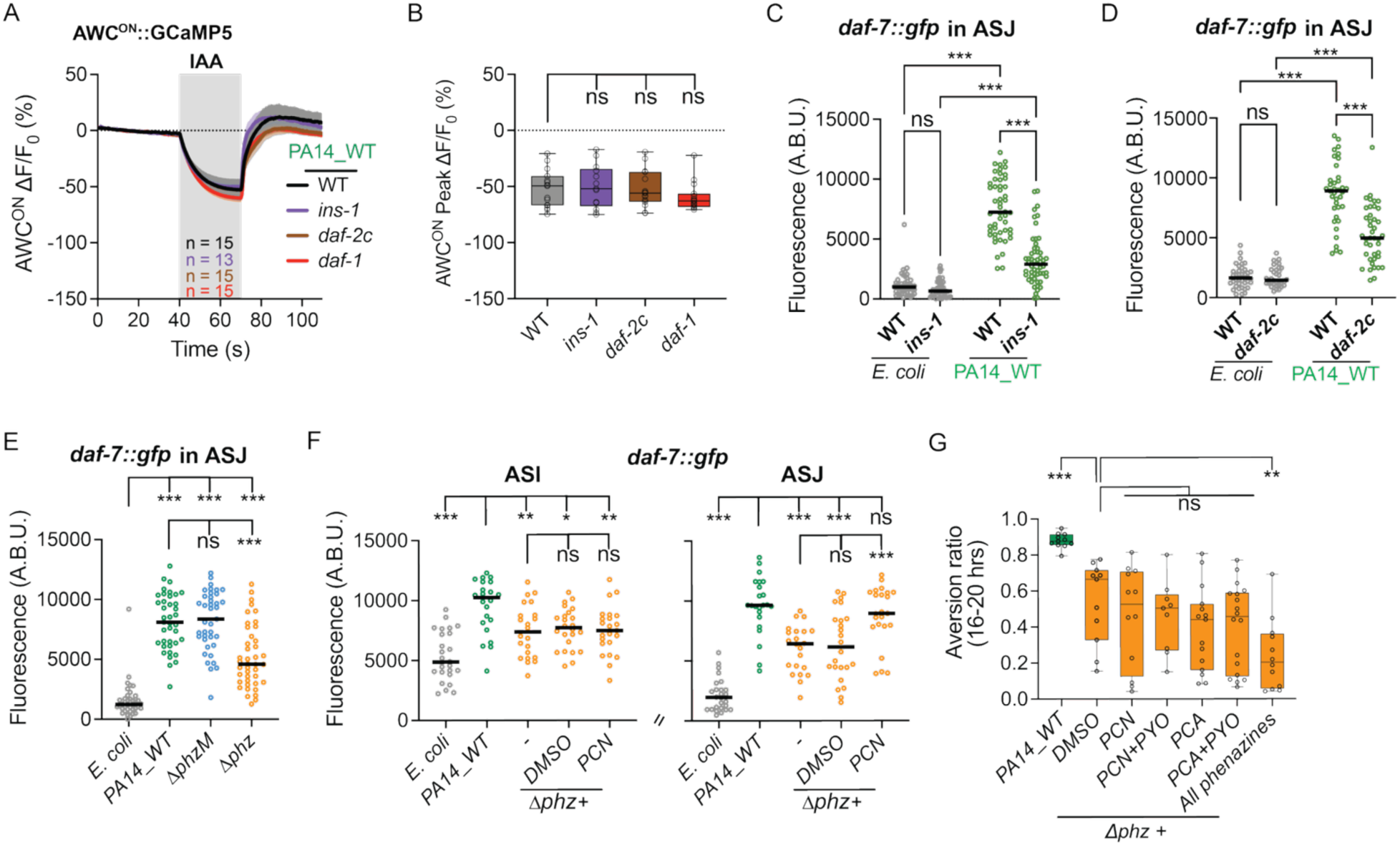
Phenazines and insulin signaling regulate *daf-7/*TGF-β expression. (A) Loss of *ins-1, daf-2c or daf-1* did not alter AWC^ON^ calcium responses to isoamyl alcohol (10^5 dilution) regardless of food experiences. Light grey shading indicates the 30 s stimulus pulse, lines represent mean response, and shaded area indicates SEM. (B) Quantification of peak changes in fluorescence intensity from (A). Each data point represents an individual animal, and figures show median, first and third quantile, and Min to Max whiskers. ns, not significant, P values were derived from one-way ANOVA corrected by Dunnett’s multiple comparisons test. (C-D) Induction of *daf-7::gfp* in ASJ neurons after PA14 exposure for 16 hours was diminished in *ins-1* mutants (C) and *daf-2c* mutants (D). The numbers of animals tested in each condition are the same as described in legends of Figures 6E and 6F. (E) Induction of *daf-7::gfp* in ASJ neurons was reduced after exposure to Δ*phz* strains. 39-42 animals were tested in each condition, as described in legends of Figure 6I. (F) Addition of PCN (200 µM) to Δ*phz* mutant for 16 hours restored induction of *daf-7* expression in ASJ neurons, but not in ASI neurons. 22-42 animals were quantified for each condition. For C-F, each data point indicates GFP fluorescence in an individual animal acquired from at least two independent assays. Results are shown with median. ns, not significant, *P<0.05, **P<0.01, ***P<0.001 by two-way ANOVA corrected by Tukey’s multiple comparisons test (C, D), or one-way ANOVA corrected by Tukey’s multiple comparisons test (E, F). (G) Combinations of phenazines did not restore lawn avoidance to Δ*phz* mutant strains. PCA (200 µM), PCN (200 µM), PYO (200 µM), and 1-HP (100 µM) were applied in each condition as indicated. The Δ*phz* mutant is depleted of all phenazine metabolites. Comparing panels F and G suggests that elevated DAF-7 in ASJ neurons is not sufficient to rescue Δ*phz* pathogen avoidance, suggesting that *daf-7* expression in ASJ is not sufficient for aversion. PCN addition also did not restore lawn avoidance to Δ*phzM* mutant strains after PA14 exposure (Figure 1G). Each data point represents the average aversion ratio across 16-20 hours in a single assay (n=9-18 across conditions). Results are shown with median ± quartiles in boxes and Min to Max whiskers. ns, not significant, **P<0.01, ***P<0.001 by one-way ANOVA corrected by Dunnett’s multiple comparisons test.

## Supplemental Video S1

Lawn avoidance of wild-type animals on PA14 across 20 hours. Video was recorded at 1 frame per minute (1200 frames in total) and sped up by 2400x. 4-6 hours, 10-12 hours and 16-18 hours were indicated.

